# Taxonomically restricted genes in the New World screwworm as candidate species-specific control targets

**DOI:** 10.64898/2026.12.02.770926

**Authors:** Giridhar Athrey, Maame Kobe Asiamah, Jonathan J. Parrott, S-H. Sze, A. M. Tarone, Phillip E. Kaufman

## Abstract

The New World screwworm, *Cochliomyia hominivorax*, is expanding northward through Central America and has re-established in the United States. Sequence-based control methods are only as species-specific as the loci they target, so lineage-unique genes are a practical priority. We screened the chromosome-level *C. hominivorax* genome for taxonomically restricted genes (TRGs) against 65 outgroup assemblies. Five genes have no detectable homolog outside the genus in translated genome searches, comparisons against 1.66 million outgroup proteins, profile-HMM searches, or structural alignments of their folded models. All five are transcribed, three are detected in testis, and all five are conserved in field-collected larvae from Belize, Mexico, and Guatemala. Two are restricted to *C. hominivorax* alone, sparing even its congener *C. macellaria*. They span 107 to 287 residues across two chromosomes, include two predicted secreted proteins, and vary twentyfold in standing polymorphism. These five TRGs are candidates for targeted genetic control.

## Introduction

The New World screwworm (*Cochliomyia hominivorax*) is an obligate wound parasite of warm-blooded vertebrates: adult females oviposit at the margins of skin lesions, and the emerging larvae feed directly on living tissue, enlarging the wound and attracting further oviposition. Left untreated, infestations are often fatal. Between the 1950s and the 1990s, systematic deployment of the sterile insect technique (SIT) eradicated the species from North and most of Central America (Knipling 1955; Wyss 2000), one of the most successful campaigns in applied entomology. A continuous barrier of sterile flies released across the Darién Gap prevented re-incursion for two decades (Vargas-Terán *et al*. 2006).

That containment barrier failed in 2023. Since then, *C. hominivorax* has advanced northward through Costa Rica, Nicaragua, Honduras, Guatemala, El Salvador, Belize, and Mexico, where it was first confirmed in November 2024. Across Central America and Mexico, surveillance programs have reported more than 209,400 animal and 2,600 human cases, including 204 human myiasis cases recorded by Mexican national surveillance between April 2025 and March 2026 (Delgado-Cuéllar *et al*. 2026). On 03 June 2026, the United States confirmed its first autochthonous animal case in Zavala County, Texas, followed by additional detections in Texas and New Mexico (USDA APHIS 2026). Live-cattle imports from Mexico, which supplied more than 60% of US cattle imports in 2023–2024, have been repeatedly suspended since November 2024, while the supply of sterile flies (roughly 100 million per week from the long-standing production facility in Panama, now being expanded in Chiapas and Texas) remains the primary operational bottleneck. Ecological niche modeling had already placed large areas of Mexico and the southern United States within the species’ potential range (Valdez-Espinoza *et al*. 2025); a veterinary threat that North American livestock management had not faced for a generation is once again present in the United States (Francesconi & Lupi 2012).

Although sterile-insect release remains the foundation of operational control, it is costly, demands continuous industrial-scale mass rearing, and acts solely through the competitiveness of released flies. Sequence-based genetic and molecular tools, including ingested double-stranded RNA (Whyard *et al*. 2009; Baum *et al*. 2007; Scott *et al*. 2013), engineered male-only strains (Concha *et al*. 2016; Scott *et al*. 2020), precision-guided sterile males (Li *et al*. 2021), and homing gene drives (Burt 2003), can in principle achieve species specificity matching the uniqueness of their target sequences. In practice, however, target selection is a central limitation. A candidate locus conserved in pollinators, parasitoids, non-target calliphorids, or livestock hosts poses unacceptable off-target risks and cannot be safely deployed. Because the selectivity of any sequence-guided intervention depends on the evolutionary distribution of its target gene, identifying lineage-specific loci is a critical prerequisite.

Taxonomically restricted genes (TRGs), defined as genes lacking recognizable homologs outside a delineated clade, represent a natural pool of candidate loci for species-specific control. TRGs occur across all sequenced genomes, comprise a substantial fraction of every coding repertoire, and are frequently implicated in lineage-specific adaptation, morphological innovation, immunity, and reproduction functions (Khalturin *et al*. 2009; Tautz & Domazet-Lošo 2011; Chen *et al*. 2013). They are well documented across insects (Wissler *et al*. 2013; Domazet-Lošo & Tautz 2003) and often perform essential biological roles; for instance, RNAi knockdown of lineage-restricted *flipflop* genes in *Tribolium* produces lethal developmental defects (Thümecke *et al*. 2017). By definition, a gene restricted to *Cochliomyia* lacks orthologs in non-target organisms outside the genus, precluding orthology-based off-target activity.

Demonstrating taxonomic restriction is nevertheless challenging, particularly within Oestroidea. Standard phylostratigraphy compares annotated proteomes across related species (Domazet-Lošo *et al*. 2007), but annotations are sparse in this superfamily: only 8 of 202 available Oestroidea assemblies carry gene annotations, and neither an annotated Chrysomyinae outgroup nor any annotated member of Tachinidae is currently available. Homolog absence must therefore be established by translated searches against unannotated, soft-masked genome assemblies, placing the full evidentiary burden on search sensitivity and threshold calibration. Prior studies of homology detection failure have shown that alignment-based age assignment frequently underestimates the age of short, fast-evolving, or compositionally biased proteins, the very features typical of putative orphan genes (Moyers & Zhang 2015, 2018; Weisman *et al*. 2020; Elhaik *et al*. 2006), a methodological concern that remains actively debated (Domazet-Lošo *et al*. 2017). Reliable TRG discovery in an annotation-poor clade therefore requires empirically measuring the detection floor rather than assuming default parameters are sufficient.

When we calibrated our detection threshold in *C. hominivorax*, we found that the dominant source of false restriction calls was not divergence past detectability, but a default BLAST filtering parameter. Here we report the five surviving candidates and their properties as candidate targets for species-specific screwworm control.

## Results

### Five *Cochliomyia hominivorax* genes lack detectable homologs outside the genus

Five protein-coding genes in the chromosome-level *C. hominivorax* annotation have no detectable homolog outside *Cochliomyia* under any search we applied: ACRADG_000755, ACRADG_006543, ACRADG_006637, ACRADG_007984, and ACRADG_008714 (Table 1; Fig. 1). They range from 107 to 287 amino acids across two chromosomes and differ in exon structure, coding density, predicted topology, expression breadth, and standing variation, representing five unrelated genes rather than a paralogous family. Two of them, ACRADG_000755 and ACRADG_006543, are confined to *C. hominivorax* itself and lack counterparts even in the congeneric secondary screwworm *C. macellaria*; the other three are restricted to the genus.

**Fig. 1.**
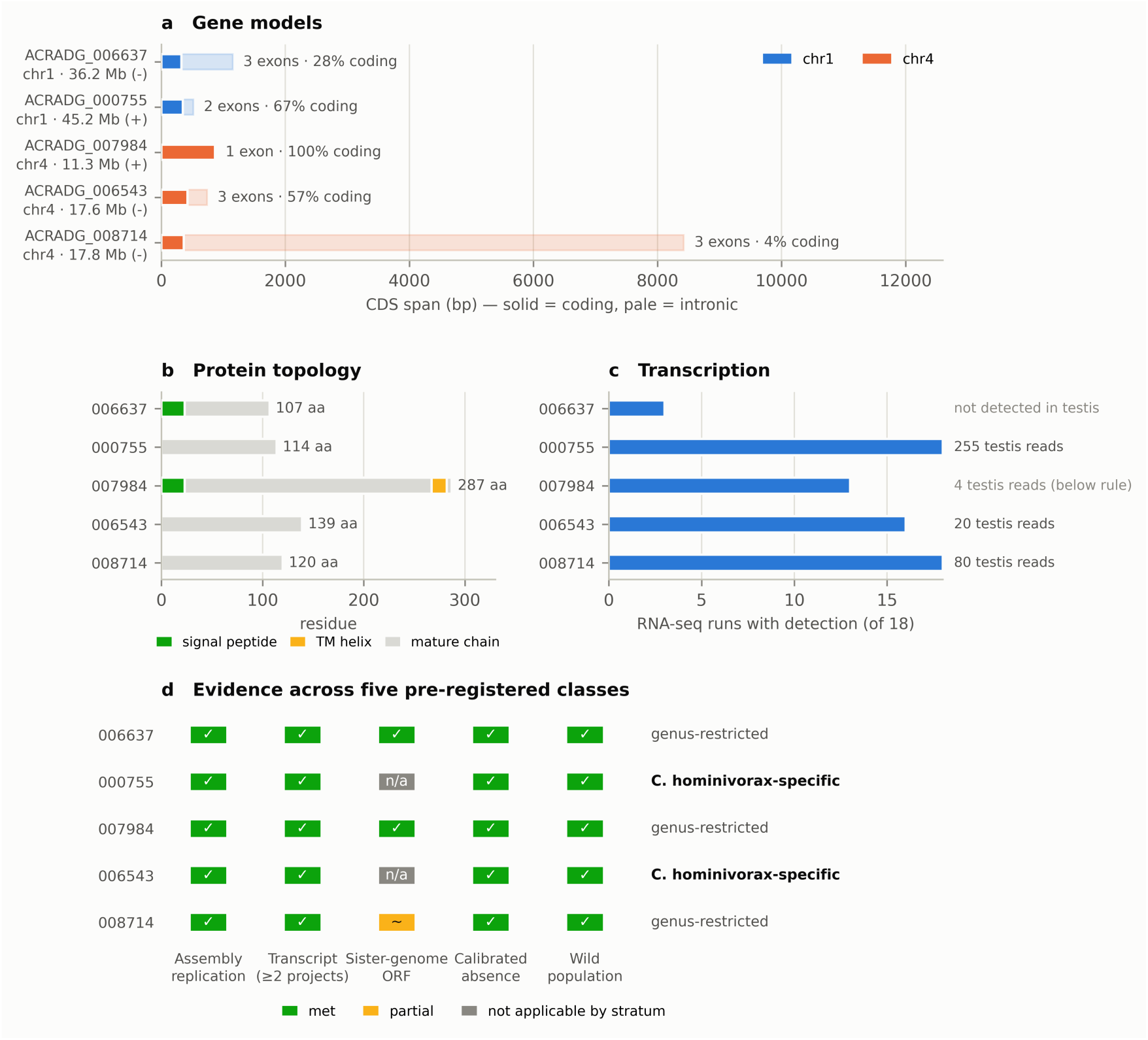
Genomic architecture, topology, expression, and evidentiary support for the five taxonomically restricted genes. (**A**) Annotated gene models drawn with exons to scale (solid boxes, coding exons; pale bars, introns). (**B**) Polypeptide length and predicted subcellular topology, showing N-terminal signal peptides supported concordantly by SignalP 6.0 and TMbed (green) and the predicted C-terminal transmembrane helix in ACRADG_007984 (amber). (**C**) Transcriptional detection across 18 RNA-seq libraries from five independent BioProjects (requiring ≥ 5 mapped reads per locus) alongside mapped read counts in the adult testis library. (**D**) Summary of evidentiary support across the five a priori quorum classes; sister-genome ORF congruence (Axis 3) is not applicable by stratum for the two *C. hominivorax*-specific genes, which lack a congeneric ortholog.

**Table 1.** Five-class evidence quorum and retention verdicts for the eight candidates surviving the unmasked re-test. Transcript support is given as runs detected / runs tested, independent BioProjects, and BioProjects outside the annotating program. Sister ORF is congruence against the *C. macellaria* assemblies.

| Gene | aa | Restriction | Transcript (runs / projects / non-ARS) | Sister ORF | Verdict |
|---|---|---|---|---|---|
| **ACRADG_000755** | 114 | *C. hominivorax* | 18/18 · 5 · 4 | n/a by stratum | **PASS** |
| Gene | aa | Restriction | Transcript (runs / projects / non-ARS) | Sister ORF | Verdict |
| **ACRADG_006543** | 139 | *C. hominivorax* | 16/18 · 5 · 4 | n/a by stratum | **PASS** |
| **ACRADG_006637** | 107 | genus | 3/18 · 2 · 1 | full-length | **PASS** |
| **ACRADG_007984** | 287 | genus | 13/18 · 5 · 4 | full-length | **PASS** |
| **ACRADG_008714** | 120 | genus | 18/18 · 5 · 4 | partial | **PASS** |
| ACRADG_002326 | 154 | genus | 2/18 · 1 · **0** | full-length | FAIL (axis 2) |
| ACRADG_008349 | 113 | genus | 2/18 · 1 · **0** | full-length | FAIL (axis 2) |
| ACRADG_005962 | 56 | genus | 7/18 · 5 · 4 | full-length | **REFUTED** |

Each candidate satisfied an *a priori* five-class evidence quorum. Because *Cochliomyia* currently has two sequenced genomes and a single annotation, we could not satisfy our original pipeline’s requirement of independent restriction across ≥ 3 members of a focal complex (Athrey *et al*. 2026). We therefore evaluated candidates across five independent classes of evidence: assembly replication, mandatory transcript support in ≥ 2 independent BioProjects (with ≥ 1 outside the annotating program), sister-genome ORF congruence where applicable by stratum, calibrated absence robustness, and presence in field-collected larvae.

The two species-specific calls were tested under fully unmasked alignment conditions. The sister-genome comparison separating a *C. hominivorax*-specific gene from a genus-restricted one was re-run against both *C. macellaria* assemblies with low-complexity masking disabled on both query and subject sides (-seg no -comp_based_stats 0). ACRADG_000755 (best E = 0.080) and ACRADG_006543 (best E = 0.024) remained without a detectable homolog, four orders of magnitude above our calibrated floor. The same unmasked run recovered the *C. macellaria* orthologs of the three genus-restricted candidates at 477, 130, and 78.6 bits, confirming that the search detects orthologs at this divergence.

Three additional genes entered the quorum evaluation and were excluded by these criteria (Table 1). ACRADG_002326 and ACRADG_008349 were detected only in PRJNA641284, the project that produced the annotation under test, illustrating the circularity that the mandatory transcript axis prevents. ACRADG_005962 is a diverged cecropin/sarcotoxin with named orthologs in 11 dipteran genomes (including *Drosophila* cecropin A1 at 52.8% identity) and carries the NCBI product name sarcotoxin-1A-like; its abundance of 135.5 FPKM is typical of an inducible antimicrobial peptide rather than a restricted gene. We do not compare the retained five candidates against these three on transcript breadth, since two of them were excluded by that criterion.

### Homolog absence holds across alignment, profile, and structural searches

To measure our absence-search sensitivity floor empirically, we searched 400 conserved single-copy positive controls and 200 shuffled negatives across 68 panel genomes under our production protocol, yielding median recovery of 100%, a mean per-genome false-absence rate of 0.246%, and zero false presences across 13,600 shuffled-negative comparisons. This fixed our operating threshold at E ≤ 1 × 10⁻⁵.

Because those conserved markers average 641 aa whereas four of the five candidates measure 107–139 aa, we also measured length-matched detectability. Across 2,000 focal proteins searched against the sister *C. macellaria* genome, detectability was 99.55% overall (1,991/2,000) but 97.52% for proteins under 150 aa, giving a 2.48% false-absence rate for the length class our candidates occupy (axis3_detectability.tsv). We use 2.48%, rather than 0.246%, whenever evaluating an individual candidate’s absence.

Three independent search workflows agreed on absence outside *Cochliomyia*. First, translated genome searches returned no hits at the calibrated threshold. Second, blastp against 1,658,745 outgroup proteins returned no hits below the floor in any genome under either a fully unmasked, unadjusted regime (-seg no -comp_based_stats 0; best E-values 3.24 × 10⁻⁴ to 0.5) or a composition-corrected regime (-comp_based_stats 2, which also masks the subject; best E-values 0.23–6.4). Third, the AlphaFold3 pipeline searching UniProt, MGnify, and BFD returned 8,208 and 5,739 homologs for two ribosomal-protein controls from the same proteome, compared with 1–5 sequences (median MSA depth 3) for the candidates (Fig. 2; msa_depth_control.tsv). The ribosomal controls confirm that the MSA pipeline recovers deep alignments when present, though two universally conserved proteins do not measure sensitivity in the sparse regime.

**Fig. 2.**
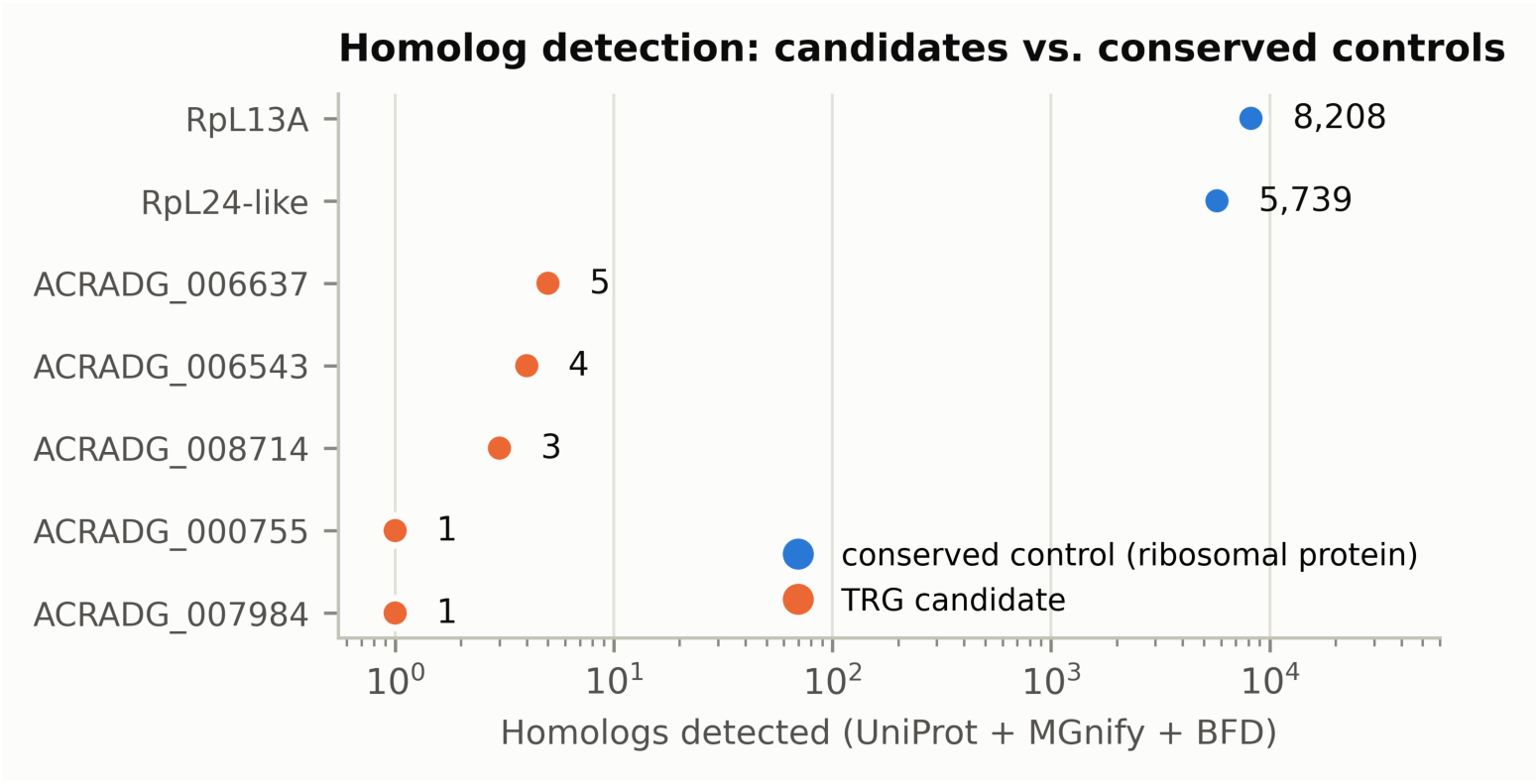
Multiple sequence alignment depth for the five candidate genes compared with conserved ribosomal controls. Number of homologous sequences recovered by the AlphaFold3 sequence-search pipeline across UniProt, MGnify, and BFD (plotted on a logarithmic scale). Two conserved ribosomal proteins drawn from the *C. hominivorax* proteome yield 5,739 and 8,208 homologs, whereas the five taxonomically restricted candidates return between 1 and 5 sequences, confirming that the search pipeline captures deep homology when present.

Because all three workflows are pairwise alignments seeded from the same query, they share sensitivity limits, so we added two methods independent of pairwise sequence similarity. Profile-HMM searches against Pfam-A (hmmscan) returned no hit at E ≤ 1 × 10⁻³ for any candidate (best E = 0.015 across all five). Structural searches of the AlphaFold3 models against the PDB (Foldseek) likewise returned nothing meeting a joint E ≤ 1 × 10⁻³ and TM-score ≥ 0.5 criterion. Two models reached TM-scores of 0.73 (ACRADG_007984) and 0.50 (ACRADG_000755), but only on short alignments of 19 and 28 residues at 10% and 32% identity (E = 5.5 and 6.5), reflecting short-fragment TM-score inflation rather than a shared global fold. Neither method is conclusive on its own, since profile searches require curated families and single-sequence structural models have low confidence, but both independent tracks corroborate the pairwise absence results.

### All five are transcribed *in vivo,* and three are detected in testis

Detection required ≥ 5 mapped reads. Across 18 RNA-seq runs from 5 BioProjects, ACRADG_000755 and ACRADG_008714 were detected in 18/18 runs, ACRADG_006543 in 16/18, ACRADG_007984 in 13/18, and ACRADG_006637 in 3/18 (Fig. 1C; axis2_summary.tsv). Maximum FPKM ranged from 0.78 (ACRADG_006637) to 6.21 (ACRADG_007984). ACRADG_006637 had the narrowest expression profile in the retained set, passing the mandatory axis across two BioProjects, including one outside the annotating program (PRJNA1146418).

#### Expression of the *C. macellaria* ortholog across development and temperature

To place the narrow detection of ACRADG_006637 in context, we searched all five candidates against a *de novo* transcriptome assembled from 93 *C. macellaria* RNA-seq libraries spanning seven developmental stages, from feeding third-instar larvae through late pupae, at three constant rearing temperatures and one fluctuating regime (Sze *et al*. 2017; PRJNA494545, PRJNA494544). ACRADG_006637 was the only candidate recovered unambiguously, matching at both nucleotide and protein level (CDS E = 3.02 × 10⁻¹¹⁴; protein E = 2.24 × 10⁻⁵⁶), as expected for a genus-restricted gene whose full-length sister ORF is documented under Axis 3. Its *C. macellaria* ortholog was detected in libraries from every stage and every temperature regime, but transcript abundance varied widely among libraries: in each group at least a quarter of libraries yielded no detectable expression, and the median was zero in four of the seven stages and three of the four temperature regimes (Fig. S8). Non-zero medians occurred in early post-feeding third instars and in early and early-middle pupae. We report this as evidence of transcription across the life cycle rather than as differential expression, because the library-level summaries available to us carry no replicate-level test. None of the 18 *C. hominivorax* runs sampled post-feeding larvae or pupae, so the narrow detection of ACRADG_006637 in *C. hominivorax* (adult antenna and adult midgut libraries) is at least as consistent with the stages that were sampled as with genuinely restricted expression.

Evolutionarily young genes across taxa are frequently testis-biased, and testis transcription provides informative biological evidence that a predicted lineage-specific ORF is genuinely expressed rather than an annotation artifact (Levine *et al*. 2006; Begun *et al*. 2007; Vibranovski *et al*. 2009; Kaessmann 2010; Zhao *et al*. 2014; Witt *et al*. 2019). Three of the five candidates met the same ≥ 5-read detection rule in the adult testis library: ACRADG_000755 (255 reads), ACRADG_008714 (80), and ACRADG_006543 (20) (testis_expression.tsv:2-6).

ACRADG_007984 yielded 4 reads, below the cutoff, and ACRADG_006637 yielded none. We applied the uniform ≥ 5-read rule here rather than relaxing it for a single library. Because germline evidence rests on a single run (SRR3681113, PRJNA324578, 54 bp reads), we report read counts without claiming tissue specificity.

### All five are conserved in field-collected larvae

Short-read WGS data from wild-caught *C. hominivorax* larvae were mapped to the candidate loci. All five candidates reached ≥ 0.85 breadth at ≥ 1× depth in every field-collected individual (axis5_summary.tsv).

The wild cohort comprises four field-collected larvae from three countries: Belize (SRR37579059, SRR37579083), Mexico (SRR37579062), and Guatemala (SRR37579063). Four additional runs in the initial panel are not wild samples and were excluded from wild-population claims: three Panama runs (SRR37579060, SRR37579061, SRR37579071) are dated weekly production batches from the COPEG mass-rearing facility at Pacora (which also supplied the reference assembly’s source animal), and SRR33955209 is the female parent of the reference assembly specimen. Because reads from colony flies mapped onto a colony-derived reference do not test for persistence in nature, we excluded them here. Across the wild-only set, this axis confirms that the five loci are conserved in natural populations rather than artifacts of the reference strain or assembly.

### Genomic architecture and protein topology

The five candidates reside on two chromosomes and span a wide range of gene architectures (**Table 2**).

**Table 2.** Genomic architecture of the five taxonomically restricted genes. Coding density is CDS length divided by CDS span. Positions are given on the chromosome-level assembly GCA_051144965.1.

| Gene | Chromosome | Position | Strand | aa | CDS exons | CDS span | Coding density | Gene span |
|---|---|---|---|---|---|---|---|---|
| ACRADG_006637 | chr1 (CM118040.1) | 36.24 Mb | − | 107 | 3 | 1,150 bp | 28.2% | 3.3 kb |
| ACRADG_000755 | chr1 (CM118040.1) | 45.20 Mb | + | 114 | 2 | 514 bp | 67.1% | 15.5 kb |
| Gene | Chromosome | Position | Strand | aa | CDS exons | CDS span | Coding density | Gene span |
| ACRADG_007984 | chr4 (CM118043.1) | 11.30 Mb | + | 287 | 1 | 864 bp | 100% | 8.4 kb |
| ACRADG_006543 | chr4 (CM118043.1) | 17.63 Mb | − | 139 | 3 | 737 bp | 57.0% | 7.2 kb |
| ACRADG_008714 | chr4 (CM118043.1) | 17.75 Mb | − | 120 | 3 | 8,424 bp | 4.3% | 13.6 kb |

Two contrasting gene models illustrate this structural diversity. ACRADG_007984 is single-exon, fully coding across its 864 bp CDS, and encodes the largest protein in the set (287 aa). At the opposite extreme, ACRADG_008714 encodes a 120 aa peptide across three exons spanning a 13.6 kb gene, with its largest coding intron measuring 7,888 bp, giving 4.3% coding density across the 8,424 bp CDS span (2.7% across the full gene span). ACRADG_006543 and ACRADG_008714 lie 119 kb apart on chr4 but show no detectable similarity in reciprocal tblastn searches (E ≤ 1 × 10⁻⁵, pair -seg no, -comp_based_stats 0) and are not paralogs.

#### Two of the five are predicted to be secreted, and three are cytoplasmic

Signal peptides and transmembrane topology were predicted with SignalP 6.0 (slow-sequential mode, eukarya) and TMbed, two methods with independent neural architectures (a transformer ensemble and a ProtT5 embedding-plus-CNN model) run locally on identical inputs (Table 3; signalp_tmbed_topology.tsv).

**Table 3.**
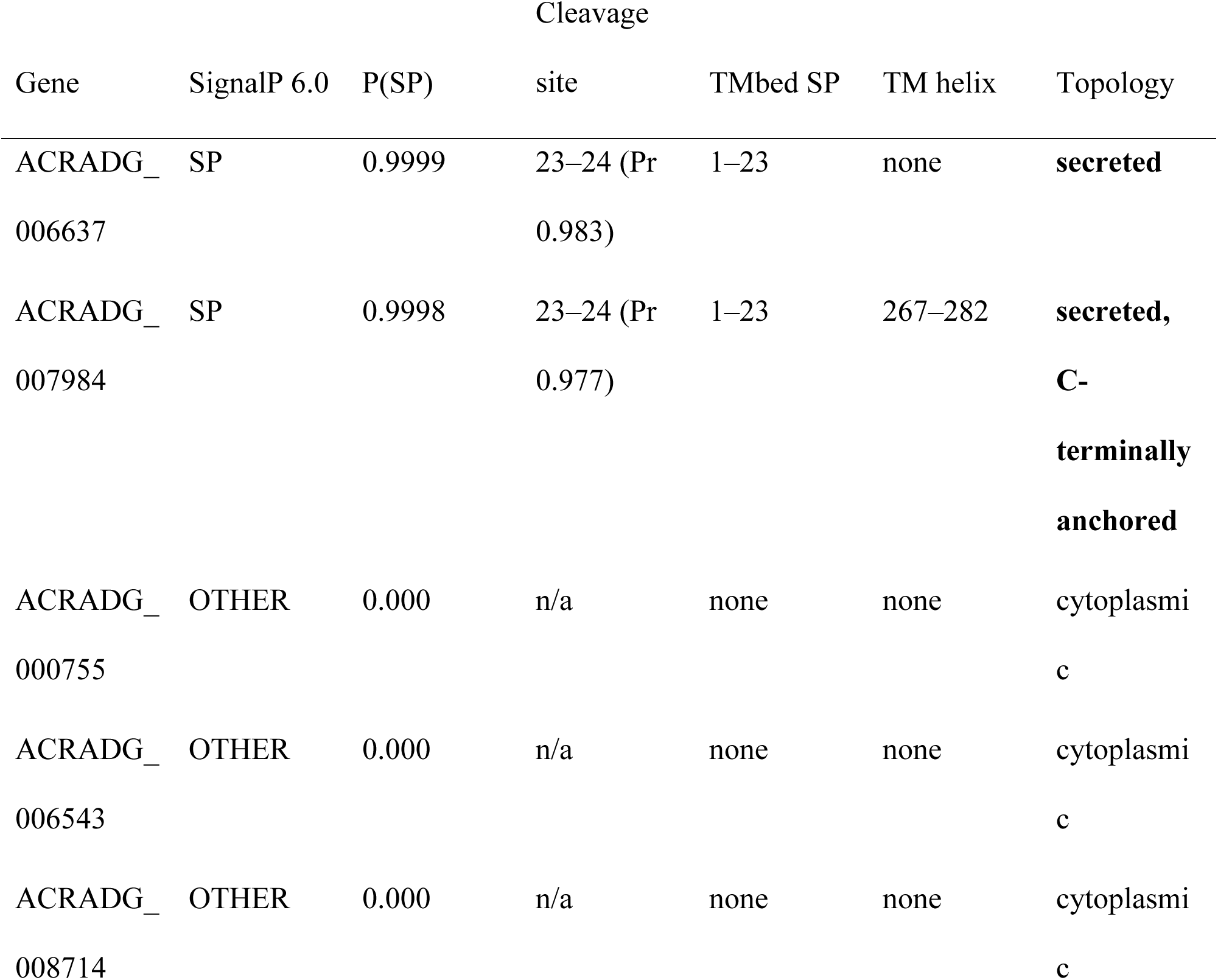
Signal-peptide and transmembrane topology predictions. SignalP 6.0 and TMbed were run locally on identical inputs. P(SP) is the signal-peptide probability; n/a marks proteins with no predicted cleavage site.

Both predictors agreed on all five calls, and for the two positives they placed the cleavage boundary identically: SignalP’s cleavage site between residues 23 and 24 matches the C-terminus of TMbed’s 1–23 signal-peptide segment. ACRADG_007984 also carries a single predicted transmembrane helix at residues 267–282, 5 residues from its C-terminus, indicating a secreted protein with a C-terminal membrane anchor. Its six predicted N-glycosylation sequons, the most in the set, are consistent with transit through the secretory pathway, whereas sequon counts in the three cytoplasmic candidates are not biologically informative because N-glycosylation occurs only within that compartment.

#### N-terminal hydropathy alone did not separate the classes

The two signal-peptide-positive candidates had the highest N-terminal hydropathy (ACRADG_007984 +1.16, ACRADG_006637 +0.88), but hydropathy ranking alone could not partition the set: ACRADG_008714 (+0.16) was hydropathy-positive yet signal-peptide-negative under both predictors, leaving the threshold in the unsampled interval between +0.88 and +0.16. We report hydropathy as a descriptive metric only (candidate_properties.tsv) and base our topology calls on the dedicated predictors.

Lineage-specific secreted effectors are common in wound-feeding and blood-feeding insects (Ribeiro & Francischetti 2003; van der Plas *et al*. 2007; Altincicek & Vilcinskas 2009; Pöppel *et al*. 2015; cf. Raffaele & Kamoun 2012), and two of the five candidates match that predicted topology. We note this as a hypothesis consistent with their predicted signal peptides rather than evidence of function, as no localization, secretion, or biochemical assay was performed.

#### Implications for target selection

The three cytoplasmic candidates are inaccessible to extracellular antibody- or surface-binding approaches; this does not affect RNAi, CRISPR-based sexing strains, or gene drives (which target the transcript or genomic locus rather than the protein), but it defines the intervention modalities applicable to each candidate.

### Disorder and linear-motif predictions converge on a single site in ACRADG_006543

None of the five proteins has a detectable homolog, a curated domain assignment, or an experimental structure, so we characterized them with methods that operate on single sequences: five intrinsic-disorder predictors (AIUPred, metapredict, flDPnn v1, flDPnn3, and ESpritz), three predictors of disordered binding regions (AIUPred-binding, the flDPnn v1 functional tracks, and DisoRDPbind), MoRFchibi for molecular recognition features, and the ELM resource for short linear motifs (Supplementary Methods; Tables S9 to S12). All five are predicted to be substantially disordered, and ACRADG_006543 is called disordered across its entire 139-residue length by all five predictors, whereas the other four show partial disorder (Table S9). That assignment agrees with its AlphaFold3 model, in which no residue reaches pLDDT 70. Because MSA depth for these targets is 1 to 5 sequences (Fig. 2), however, model confidence is not independent of the homology sparsity itself, and we treat the structural model as concordant rather than as a sixth predictor.

Across the 767 residues of the five proteins, exactly one position carries both binding-predictor and motif evidence (**Fig. 4**). In ACRADG_006543, the only well-defined MoRFchibi peak in the set (maximum MC 0.758 at V88, 2.9 SD above that protein’s own mean), the flDPnn v1 protein-binding call (residues 79 to 90, reaching 1.000 at 79 to 81), and the single protein-binding segment that DisoRDPbind calls anywhere in the five proteins (residues 77 to 83) overlap at residues 79 to 83. The same window carries an ELM motif cluster centered on T80 and Y81: a WW-domain ligand (LIG_WW_1, 78 to 81), two SH2 ligands (LIG_SH2_SFK_2 and LIG_SH2_NCK_1, 79 to 85), an FHA ligand (LIG_FHA_1, 78 to 84), and a Pin1 docking motif (DOC_WW_Pin1_4, 74 to 79). One method dissents: AIUPred-binding places its highest scores at 36 to 45 and 94 to 108.

Two controls argue against the most obvious artifacts. First, the convergent window is not the hydrophobic one: across all 128 twelve-residue windows of ACRADG_006543, residues 79 to 90 rank 37th at a Kyte–Doolittle value of −0.62, whereas the maximum (residues 55 to 66, +0.94) draws no binding call from any predictor (Fig. 4B). Second, the other four candidates carry 22 to 63 retained ELM motifs each and yet receive no binding-predictor support anywhere, so motif density alone does not generate this convergence. Both controls have limits. The motif classes retained here act in the cytosol and nucleus, which makes them interpretable for the three cytoplasmic candidates but not for the two predicted secreted proteins, and ACRADG_006543 is itself the most motif-dense protein in the set (52 retained hits, 0.37 per residue), so chance matches are most expected precisely where the convergence occurs.

ACRADG_006543 also carries a second, chemically distinct module. flDPnn v1 and DisoRDPbind both assign nucleic-acid binding to residues 1 to 26, which contain the basic stretch RRKGKK (residues 9 to 14) and match three variant forms of a classical monopartite nuclear localization signal, although the two methods disagree on whether the partner is DNA or RNA. All of this evidence is computational and no motif reported here is experimentally established. We therefore draw one narrow conclusion: residues 79 to 83 of ACRADG_006543 are the only site in the candidate set prioritized by independent computational lines of evidence, and the discriminating experiment is well defined, since substituting Y81 with phenylalanine should retain WW-type and abolish SH2-type binding, while Y81E tests the phosphorylation-gated interpretation.

### Standing variation differs twentyfold across the candidate set

Because sequence-based interventions rely on sequence conservation across natural populations, we quantified segregating variation at each locus in the four field-collected larvae (**Table 4**, wild-only subset; Fig. 3).

**Fig. 3.**
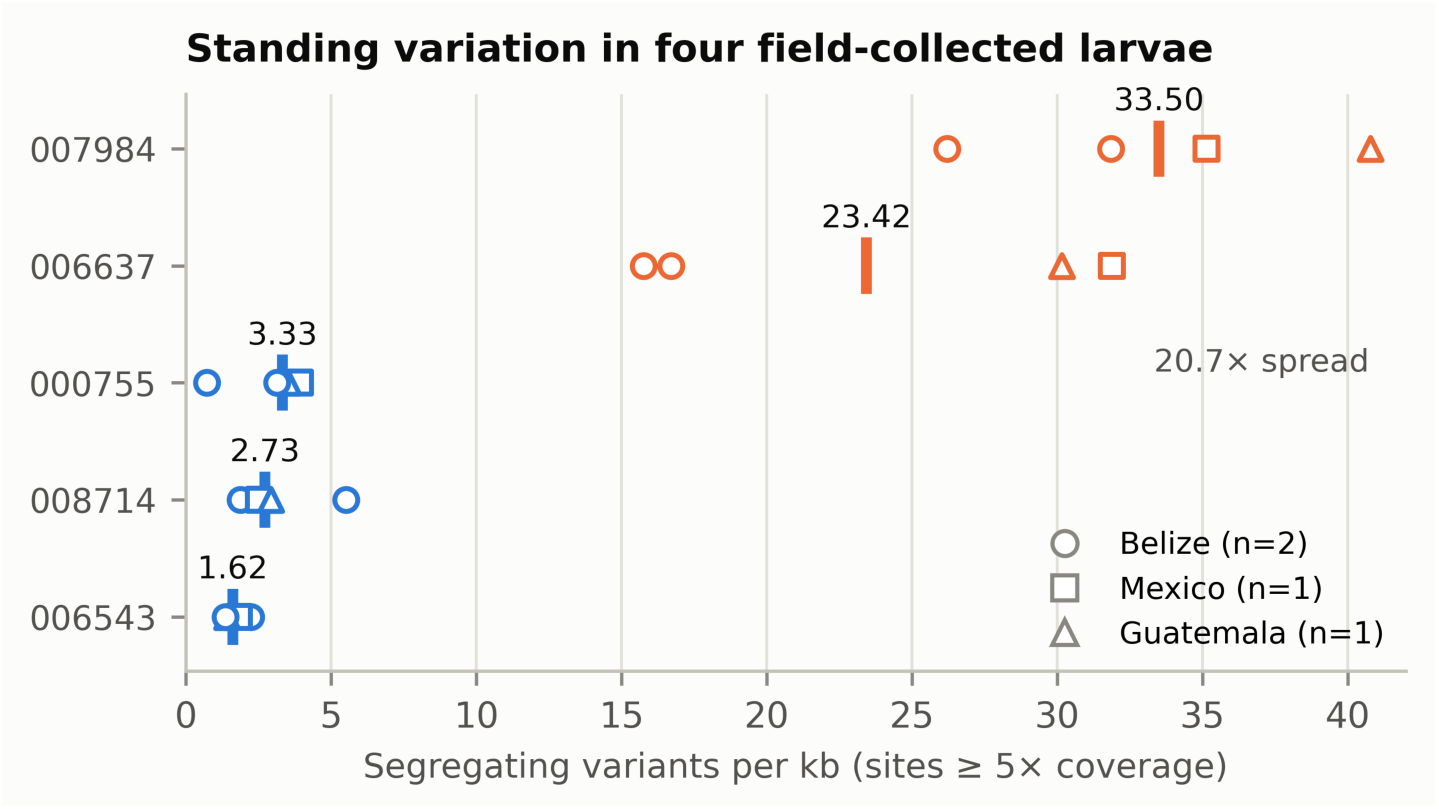
Standing sequence variation across candidate loci in wild-collected *C. hominivorax* larvae. Segregating variant sites per kilobase across positions with ≥ 5× read depth in four field-collected larvae from Belize (*n* = 2), Mexico (*n* = 1), and Guatemala (*n* = 1). Vertical bars indicate the wild cohort median, and open symbols denote individual larvae. Candidate loci partition into low- and high-diversity groups separated by 20.7-fold across all four wild specimens and all three countries.

**Table 4.** Standing sequence variation at the candidate loci. Median segregating variant sites per kilobase across positions at ≥ 5× read depth in the four field-collected larvae from Belize (n = 2), Mexico (n = 1) and Guatemala (n = 1).

| Gene | Median variants/kb (wild, n=4) |
|---|---|
| ACRADG_006543 | **1.62** |
| ACRADG_008714 | **2.73** |
| ACRADG_000755 | **3.33** |
| ACRADG_006637 | **23.42** |
| ACRADG_007984 | **33.50** |

The candidates separated cleanly into two groups an order of magnitude apart across all four individuals and all three countries. ACRADG_006543, ACRADG_008714, and ACRADG_000755 carried 1.6–3.3 variants per kb, whereas ACRADG_006637 and ACRADG_007984 carried 23.4 and 33.5 variants per kb, a 20.7-fold spread between the extremes. For a target intended to be matched by a fixed sequence across a geographically distributed wild population, that difference is substantial.

We report these polymorphism rates descriptively, without converting them into a composite score or selecting a single top candidate. Target prioritization requires empirical phenotyping and an off-target analysis beyond the scope of this study (Limitations), rather than *post hoc* weighting of computational metrics.

### Low-complexity filtering accounts for most apparent orphans in the initial screen

The final catalog is small because the filtering audit was stringent. Phylostratigraphic assignment across our ten-rank ladder initially flagged 54 genes as restricted at or below the genus level (0.43% of 12,429 staged proteins). Re-testing those 54 candidates with low-complexity masking disabled on both sides (-seg no -comp_based_stats 0) refuted 46 of them: genuine homologs had been masked in compositionally biased queries under default settings, but were recovered at up to 520 bits when unmasked, with 39 of the 46 refutations replicating across all seven Chrysomyinae genomes. Eight candidates survived that unmasked re-test, and five cleared the evidence quorum.

Removing these 46 masking artifacts was essential for isolating artifact-free TRGs. A screen run at default BLAST settings would have reported 54 restricted genes in this genome, 46 of which were false positives. The two groups cannot be separated by inspection because the false positives are short and compositionally biased, much like true restricted genes. The mechanism, parameter pairs, and prior literature are detailed in Materials and Methods. Notably, the empirical false-presence rate of the unmasked search was zero in the length class the candidates occupy (0 of 9 shuffled negatives under 150 aa; Wilson 95% CI approximately 0–30%), compared with 31.4% for shuffled negatives of 600 aa and above, confirming that the refutations were not artifacts of over-sensitive search and that the five surviving candidates rest on empirically bounded error rates in both directions.

## Discussion

Two primary conclusions follow from this work: one regarding candidate targets for screwworm control, and one regarding how restricted-gene catalogs are constructed.

### Species- and genus-restricted candidates as potential control targets

ACRADG_000755 and ACRADG_006543 are restricted exclusively to *C. hominivorax*. A sequence-based intervention targeting either locus would, at the orthology level, spare even the congeneric secondary screwworm *C. macellaria*, a facultative carrion-feeding blowfly that is not a primary agent of myiasis and whose larvae frequently co-inhabit the same wounds. Achieving discrimination between sympatric sister species is rarely feasible with conserved targets, illustrating the specific advantage of taxonomically restricted genes. The remaining three candidates are restricted to *Cochliomyia*, which still represents a far narrower taxonomic footprint than any conventional insecticidal target.

Among the five candidates, ACRADG_007984 and ACRADG_006543 represent contrasting profiles of target attributes based on current evidence. ACRADG_007984 is the largest protein in the set (287 aa), is encoded by a single uninterrupted coding exon, exhibits the highest transcript abundance (6.21 FPKM), shows low-level reads in testis, and is predicted to be secreted with a C-terminal membrane anchor, yet it also carries the highest standing polymorphism in the wild cohort at 33.50 variants per kb. Conversely, ACRADG_006543 is strictly species-specific, has the lowest standing variation at 1.62 variants per kb, and is detected in 16 of 18 RNA-seq runs across five independent BioProjects, but encodes a 139 aa cytoplasmic protein without functional annotations. Its only functional lead is computational: residues 79 to 83 carry the single convergent disorder-binding and linear-motif signal in the candidate set (Fig. 4). How to weigh biochemical accessibility against sequence invariance is an empirical question that this study frames for functional testing.

**Fig. 4.**
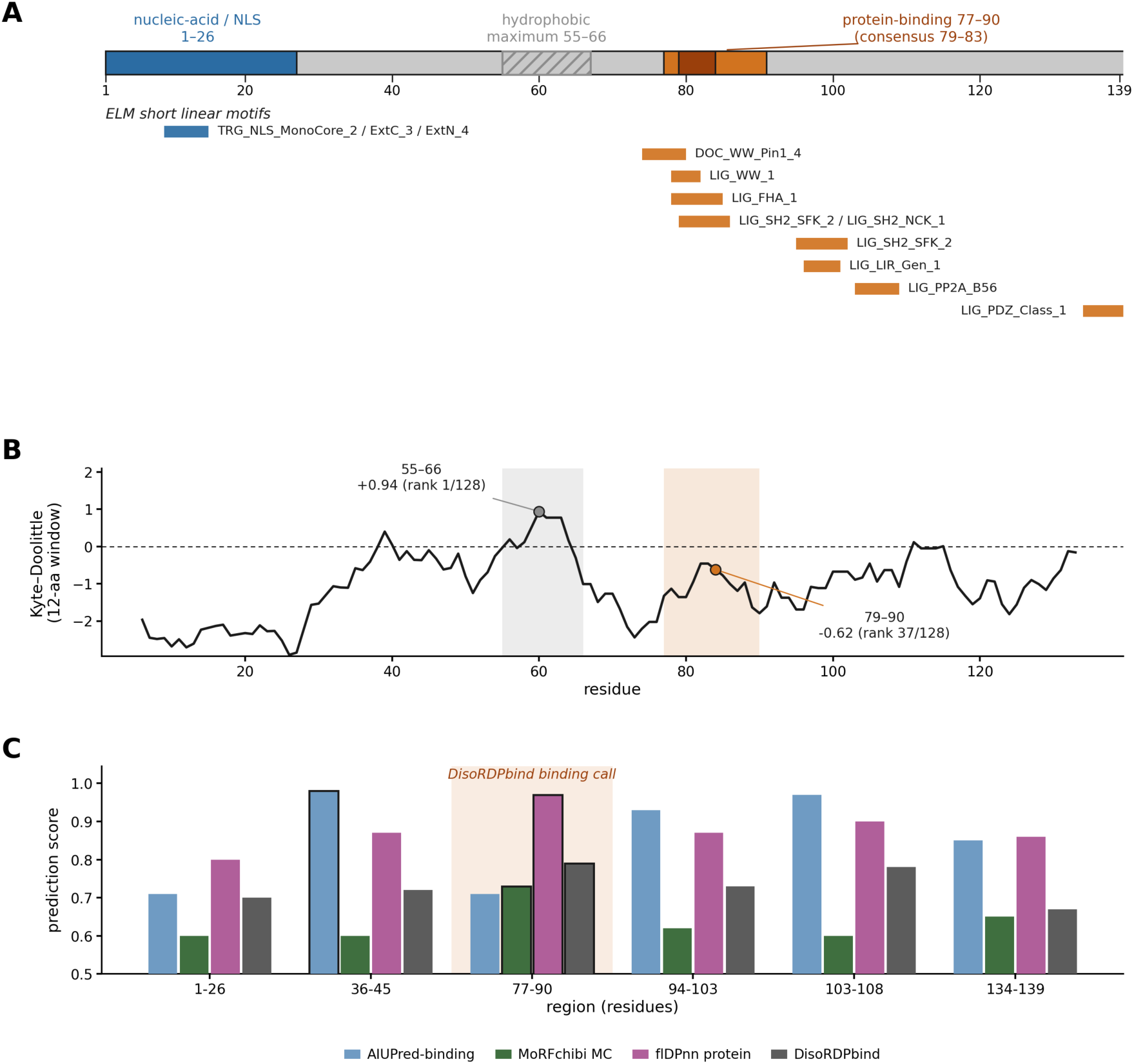
Convergent disorder-binding and linear-motif predictions in ACRADG_006543. (**A**) Schematic of the 139-residue protein showing the N-terminal nucleic-acid-binding and nuclear-localization module (residues 1 to 26, blue), the hydrophobic maximum used as a negative control (55 to 66, hatched), and the convergent protein-binding region (77 to 90, orange) with its five-residue consensus (79 to 83, dark orange). ELM short linear motifs are drawn below, one per row. (**B**) Kyte–Doolittle hydropathy over 12-residue windows, computed from the deposited sequence. The convergent window ranks 37th of 128 at −0.62, whereas the hydrophobic maximum at 55 to 66 (+0.94) attracts no binding call. (**C**) Regional scores from four binding predictors; black outlines mark each predictor’s highest-scoring region. MoRFchibi, flDPnn v1 and DisoRDPbind peak at 77 to 90, where DisoRDPbind makes its only protein-binding call across all 767 residues of the five candidates, whereas AIUPred-binding peaks elsewhere. All values are computational predictions; no motif shown here is experimentally established.

### Matching candidate properties to genetic and RNAi control modalities

A viable control target must satisfy two independent requirements: disrupting it must impose a real fitness or fertility cost on the pest, and its sequence must not harm non-target organisms. We selected our five candidates on the second criterion and have not tested the first. The comparative evidence does not favor larval lethality as the likely phenotype. In a genome-wide RNAi screen in *Tribolium castaneum*, 90.4% of the genes that produced strong lethal phenotypes had orthologs across other insects, so the targets with the highest knockdown efficacy were predominantly conserved rather than lineage-restricted (Cedden & Bucher 2024). In *Drosophila,* young genes that had scored as RNAi-lethal were re-tested by CRISPR/Cas9 mutagenesis, and most mutants proved viable, functioning primarily in male reproduction (Kondo *et al*. 2017). The function and fitness costs of disrupting a taxonomically restricted gene therefore remain open, and male fertility is the more promising phenotype to assay.

These comparative examples, while limited in quantity, highlight which control modalities they best fit. Larval lethality is neither the only useful control phenotype nor the mechanism underlying current screwworm eradication: the sterile insect technique suppresses populations through male reproductive failure, and nearly every deployed or proposed genetic enhancement for *C. hominivorax* (transgenic sexing strains, conditional female lethality, and precision-guided sterile males) targets sex determination or fertility rather than larval viability (Concha *et al*. 2016; Scott MJ *et al*. 2020; Li *et al*. 2021). Our expression results point in the same direction, albeit on limited germline data: three of the five candidates pass our detection threshold in an adult testis library (and a fourth, ACRADG_007984, yields 4 mapped reads against the 5-read cutoff), and male reproduction is repeatedly found to be enriched for young gene functions (Kondo *et al*. 2017); in *Drosophila*, putatively *de novo* genes lacking homologs outside their clade are strictly required for spermatogenesis (Gubala *et al*. 2017). A restricted gene whose disruption sterilizes males rather than killing larvae could be integrated directly into male-release programs, and targeted CRISPR/Cas9 mutagenesis is already established in *C. hominivorax* (Paulo *et al*. 2019).

The role of taxonomic specificity in field control also differs fundamentally from laboratory lethality screens in beetles. Those genome-wide screens optimized knockdown efficacy across a gene set where taxonomic specificity was not a design constraint. For *C. hominivorax*, however, specificity is a primary ecological and regulatory requirement: the species shares wounds and habitats with other calliphorids, and the off-target profile of an environmental dsRNA formulation is governed by contiguous sequence matches of roughly 21 nucleotides, which is why non-target risk assessment for deployed dsRNAs relies on sequence-complementarity screening against local fauna (Bachman *et al*. 2013). A highly potent target conserved across non-target insects cannot be safely deployed at any potency, whereas the phenotypic potency of a lineage-specific candidate can be tested empirically. We can screen potency among orthology-free candidates, whereas we cannot engineer taxonomic specificity into a conserved housekeeping gene.

We emphasize that the present study is computational and does not include wet-lab functional data. No knockdown, localization, phenotypic assay, or off-target scan has yet been performed for any of the five candidates. However, the experiments required to evaluate them in *C. hominivorax* are well defined and feasible: CRISPR disruption or RNAi knockdown of each candidate scoring both larval viability and adult male fertility, a 21-mer sequence-complementarity screen against non-target fauna in the release zone, and proteomic tests of whether the two predicted secreted proteins appear in larval excretory–secretory material. For ACRADG_006543, peptide-binding assays of residues 77 to 90 against WW- and SH2-domain panels, with the Y81F substitution as the discriminating control, would test the one site that the prediction analysis prioritizes.

### Implications of subject-side low-complexity filtering for orphan-gene catalogs

One methodological finding from our screen generalizes beyond this genome. It is well known that low-complexity masking can produce false orphan calls: insect comparative genomics studies have re-tested candidate orphans with filtering disabled since Wissler *et al*. (2013), and Vakirlis *et al*. (2020) excluded low-complexity proteins for the same reason. What has been less appreciated is which specific BLAST+ filter drives these false absences. Query-side filtering has been disabled as routine practice in lineage-specific gene annotation (Rogers *et al*. 2014), and the effect of composition-based statistics on low-complexity comparison has been characterized directly (Jarnot *et al*. 2022), but neither connects the subject-side filter to gene-age inference.

Vakirlis *et al*. (2020) ran blastp under default settings, where the query sequence is not masked (-seg no by default), meaning that the filtering artifacts they observed must have come from the subject-side SEG masking that composition-based statistics apply automatically to database sequences. Passing -seg no does not disable this database-side filter, and that behavior is omitted from both relevant CLI flag descriptions while NCBI’s parameter documentation states that filtering applies only to queries. Investigators who follow published guidance to disable -seg therefore still retain subject-side masking: for example, phylostratr passes -seg no by default without setting -comp_based_stats, leaving subject-side masking active at its default value of 2 (Arendsee *et al*. 2019). Similarly, Moyers and Zhang (2018) evaluated BLASTP parameter settings and concluded that defaults were adequate, but tested -comp_based_stats at 0 and 1 rather than its default of 2, where subject-side masking is active.

Our practical recommendation is straightforward: report the full (-seg, -comp_based_stats) parameter pair rather than -seg alone, and re-test candidate orphan sets with masking disabled on both sides (-seg no -comp_based_stats 0) before interpreting restricted-gene counts. We observed 46 refutations among 54 initial candidates in *C. hominivorax* and do not extrapolate that specific proportion to other taxa, only the necessity of the check. This masking artifact is distinct from classical homology detection failure (Moyers & Zhang 2015, 2018; Weisman *et al*. 2020), which reflects genuine sequence divergence past alignment sensitivity; here, outgroup homologs sharing up to 99% identity are present and readily alignable, but fail to reach threshold because low-complexity segments are masked during rescoring. Because analytical corrections for homology detection failure operate on search output, filter auditing must precede rate-decay adjustments.

### Operational scope of alignment-based restriction calls

Throughout this study, we use the term “taxonomically restricted” to mean that no homolog is detectable by alignment at an empirically calibrated sensitivity level, which is a narrower statement than proving no evolutionary counterpart exists. This operational definition is standard for sequence-based phylostratigraphic claims, and we state it explicitly to bound our conclusions.

### Limitations

#### Shared sensitivity limits of alignment-based absence searches

A gene family diverged beyond pairwise alignment sensitivity would escape detection across our translated genome search, the outgroup proteome blastp search, and the AlphaFold3 MSA pipeline simultaneously. Profile-HMM and structural searches do not share that pairwise ceiling and likewise returned no hits, which mitigates this concern without eliminating it: a rapidly evolving insect family may lack a curated Pfam profile, and *ab initio* structural models for single-sequence orphans carry low confidence. Moreover, the 2.48% false-absence rate for proteins under 150 aa was measured on conserved dipteran genes rather than orphan-like sequences, and thus represents a lower bound on the miss rate.

#### Taxonomic scope of the unmasked genome re-test

The fully unmasked tblastn re-test (-seg no -comp_based_stats 0) was run to completion across all seven Chrysomyinae genomes and both *C. macellaria* sister assemblies. At the Calliphoridae and Oestroidea ranks, however, our screen relied on the DIAMOND proteome track rather than unmasked six-frame genome searches, leaving a possibility that an unannotated homolog at those ranks was missed. Broad-scale outgroup exclusion for the five candidates rests primarily on the unmasked search against 1,658,745 annotated outgroup proteins.

#### Thinner evidentiary support for two candidates

While all five retained genes satisfy the a priori quorum, two sit closer to the inclusion thresholds than the other three. ACRADG_006637 passed the mandatory transcript axis on 3 of 18 RNA-seq runs and yielded no reads in the testis library, whereas ACRADG_008714 showed partial (30–32% query coverage) rather than full-length sister-ORF conservation. Both genes also carried sub-threshold outgroup hits that the 2 × 2 filtering comparison attributes to compositional adjustment rather than masking, placing them closer to the floor than the other three.

#### Sample size of independent assemblies and wild specimens

Assembly replication rests on one truly independent genome assembly: of the two comparison assemblies, one is the alternate haplotype of the focal individual, leaving the NCSU assembly as the sole independent replicate (distinct insects, laboratory, and sequencing). Similarly, wild-population confirmation rests on four larvae from three countries, and testis detection derives from a single unreplicated run.

#### Absence of experimental phenotyping and off-target screening

No knockdown, localization, phenotypic assay, or 21-mer off-target complementarity scan has yet been performed for any of the five genes. They are proposed strictly as candidate targets on the basis of taxonomic restriction, transcription, and wild-population conservation, and empirical off-target screening is a prerequisite for any field deployment. Whether disrupting these candidates yields a strong fitness or fertility phenotype also remains an open question, as genome-wide RNAi screens in *Tribolium castaneum* found high-efficacy lethal targets to be predominantly conserved (Cedden & Bucher 2024). Taxonomic specificity is a prerequisite for safe deployment, not proof of efficacy.

## Materials and Methods

### Reporting conventions for low-complexity filtering

Because a central methodological finding of this study involves default filtering in BLAST+, we state our reporting convention before describing the searches. Low-complexity masking in BLAST+ is not controlled solely by the -seg flag. Instead, -seg governs masking of the query sequence only: tblastn enables query SEG filtering by default using the constants -seg 12 2.2 2.5, whereas blastp disables query filtering by default (-seg no). Independently of -seg, both programs apply SEG masking to the subject (database) sequences whenever composition-based statistics are enabled (-comp_based_stats 2 by default). Subject sequences are filtered with more permissive constants than queries (window = 10, locut = 1.8, hicut = 2.1), and masked residues are replaced by X, which scores negatively against every residue including itself. This masking is applied when candidate alignments are rescored and is bypassed for near-identical sequence pairs, so its penalty falls on divergent homologs, the very outgroup hits on which restriction calls depend. Subject-side masking is omitted from the -seg help description and cannot be toggled independently; the only way to disable it is to set -comp_based_stats 0, which simultaneously turns off compositional score adjustment (Wootton & Federhen 1993; Altschul *et al*. 1997; Schäffer *et al*. 2001; Gertz *et al*. 2006; Camacho *et al*. 2009).

Consequently, a Methods section reporting only -seg no specifies just half of the active filtering regime. Throughout this study, we report the full (-seg, -comp_based_stats) parameter pair for every search, explicitly noting whenever a flag was left at its program default, and we recommend this standard generally. For annotation-free orphan-gene discovery, including work built on our parent pipeline (Athrey *et al*. 2026), candidate sets should be re-tested with masking disabled on both query and subject sequences before interpreting restricted-gene fractions. Where the effects of subject masking and score adjustment must be separated, an alignment tool that exposes them independently is required; because BLAST+ couples them, that decoupling experiment is specified as a future check (see Limitations).

### Genome resources and the absence panel

GenBank accessions and assembly metrics for the focal (Hickner *et al*. 2026; Tandonnet *et al*. 2023), sister, and replicate genomes, along with staging protocols, MD5 checksum verification, and divergence-time calibration of the taxonomic ladder, are detailed in the Supplementary Methods; accession-level panel metadata are provided in Table S1.

### Survey and panel selection

Available Oestroidea genome assemblies were inventoried from NCBI Datasets and Entrez, yielding 202 assemblies across 101 species, of which only 8 assemblies (covering 5 species) carry gene annotations. By family, the inventory comprises 117 Tachinidae, 43 Calliphoridae, 25 Sarcophagidae, 10 Polleniidae, 5 Rhinophoridae, and 2 Rhiniidae, while Oestridae has zero available assemblies. Because neither an annotated Chrysomyinae outgroup nor any annotated Tachinidae assembly exists in public databases, homolog absence had to be established through translated searches against unannotated genomes rather than proteome comparisons. Across the 202 assemblies, 69 are assembled at chromosome level, 70 at scaffold level, and 63 at contig level.

The outgroup absence panel was selected using a pre-specified sequential rule: we excluded alternate pseudohaplotypes, required a sensitivity floor of contig N50 ≥ 10 kb and total assembly length ≥ 100 Mb, and then selected one representative per species by prioritizing chromosome-level status, highest scaffold N50, highest contig N50, presence of annotation, and most recent release. Within tiers T2 and T3 (Calliphoridae and Rhiniidae), we retained every species with a qualifying genome; within tier T4 (Tachinidae), we restricted selection to chromosome-level assemblies to bound the per-genome false-absence rate, yielding all 32 chromosome-level Tachinidae rather than all 117 tachinid assemblies. Twenty-six of the 101 surveyed species lacked any assembly meeting the minimum quality floor and were excluded.

This rule yielded a panel of 67 genome assemblies, one per species: 15 Calliphoridae, 32 Tachinidae, 12 Sarcophagidae, 5 Polleniidae, 2 Rhinophoridae, and 1 Rhiniidae. By design, the 67-genome set includes the focal *C. hominivorax* assembly and the primary *C. macellaria* sister assembly as search targets, leaving 65 non-*Cochliomyia* outgroup assemblies in the panel. Within the 67 assemblies, 65 fall into the high-sensitivity tier (contig N50 ≥ 100 kb) and 2 into the medium tier (10–100 kb: GCF_022045245.1 *Lucilia cuprina*, contig N50 65,274 bp; GCA_005959815.1 *Sarcophaga bullata*, 19,090 bp); none is low. Two assemblies were designated unusable for absence calls on contiguity grounds and contribute homolog presences only (*Chrysomya rufifacies* GCA_014858695.1 and *Phormia regina* GCA_001735545.1), leaving 5 absence-usable genomes of the 7 searched at the Chrysomyinae rank. Accession-level panel metadata, contiguity metrics, sensitivity tiers, calibrated per-genome recovery, masked fractions, and QC flags are provided in Supplementary Table S1.

### Phylostratigraphic discovery

Staging of the focal proteome and the taxonomic ladder’s minimum-representation requirements are described in the Supplementary Methods.

### Two-track stratum search

Ranks 1–5 (Vertebrata, Insecta_other, Diptera_basal, Schizophora, and Calyptratae) used our parent pipeline’s proteome track unchanged (Athrey *et al*. 2026), running diamond blastp --ultra-sensitive at E ≤ 1 × 10⁻³ against one concatenated proteome database per stratum (3, 19, 8, 16, and 6 proteomes, respectively). Ranks 7 and 6 also include proteomes (6 Calliphoridae, 1 Oestroidea) and received this track in parallel.

Ranks 9–6 used tblastn of focal proteins against soft-masked genomes at E ≤ 1 × 10⁻⁵, the engine and threshold established in our empirical calibration (Absence-search calibration). Because direct whole-genome tblastn is computationally prohibitive (a timing benchmark of 300 focal proteins against one soft-masked sister genome on 8 threads exceeded 53 minutes, i.e., ≥ 39 hours per genome, projecting to ∼2.9 days for ranks 9–8 and ∼27 days for ranks 9–6 at 4-way concurrency), we adopted a two-stage cascade:

- **Stage A (prefilter).** miniprot v0.18 (0.18-r281) protein-to-genome alignment under permissive settings (--outs=0.5 --outc=0.05 --outn=6 -N 60) across all 12,429 proteins × 73 genomes: 73/73 genomes completed in 4,391 s total CPU time (∼73 min wall-clock time at 4 × 8 threads).
- **Stage B (calibrated tblastn test at E ≤ 1 × 10⁻⁵).** Run wherever it could affect a call: every Stage-A-empty pair was searched against the full genome; Stage-A-flagged genes were searched against their flagged loci with -dbsize set to the full genome length so that the Karlin–Altschul search space and E-value equaled the whole-genome value (avoiding the ∼2.4-fold E-value inflation that would occur on a 227 Mb subset of a 554 Mb genome); and a closure pass re-searched every flagged-but-unconfirmed pair against the full genome.

Because every Stage-A-empty pair was searched against the full genome in Stage B, the prefilter’s false-negative rate was measured exactly rather than sampled: at E ≤ 1 × 10⁻⁵, full-genome tblastn rescued 174 of 375 empty pairs in Cochliomyia_genus (46.4%) and 873 of 1,153 in Chrysomyinae (75.7%). Because a 75% miss rate far exceeds our a priori 1% bar, the prefilter was used only to localize hits and never to call absence. After closure, the 111,861 rank-9/8 pairs (9 genomes × 12,429 genes) partitioned into 1,528 Stage-A-empty, 1,328 flagged-unconfirmed, and 109,005 confirmed-present pairs; 2,856 pairs (2.55%) received the full-genome calibrated search, backing every absence call in this study. Closure completed on 9/9 genomes and rescued 51 additional pairs missed by the locus-restricted search, with per-genome classes summing to 12,429 and overall totals to 111,861.

### Candidate assignment rule and exclusions

Each gene was assigned to the oldest phylostratum in which it achieved an alignment bitscore of at least 50, classifying genes with no hit ≥ 50 bits at rank ≤ 8 as initial restricted candidates. To evaluate sensitivity to this cutoff, we recalculated candidate counts across lower bitscore thresholds: lowering the cutoff from 50 to 45, 40, and 35 reduced the candidate count from 54 to 43, 38, and 34, respectively, with 16 of the 54 candidates carrying an older-stratum hit at 41– 49.7 bits (flagged per row as threshold_fragile). The 54 initial candidates comprised 37 apparent focal orphans (no hit ≥ 50 bits in any stratum including the sister species; 23 with no alignment rows and 14 with sub-threshold hits only) and 17 genus-restricted candidates (present in Cochliomyia_genus, i.e., *C. macellaria*, and absent from older strata). The initial restricted fraction of 54/12,429 (0.43%) fell well within expected bounds, with 70.28% of the proteome tracing back to Vertebrata. Across intermediate strata, gene counts declined toward younger ranks apart from four local inversions; two of these (Diptera_basal to Schizophora, 406 versus 784 genes; and Oestroidea to Calliphoridae, 48 versus 86 genes) reflect denser proteome sampling in the younger stratum (8 versus 16, and 1 versus 6 assemblies) rather than evolutionary bursts.

Two quality-control exclusions were applied throughout: the 6 scaffolds flagged by our Tachinidae host-contamination audit (Supplementary Methods) were masked, and the two absence_usable=no assemblies were permitted to contribute homolog presences but never absences.

Syntenic context for candidates at rank ≥ 8 was evaluated using classify_synteny.py within the pipeline container, using its DIAMOND anchor-projection workflow. Because no annotated Chrysomyinae outgroup genome exists, outgroup gene models were generated by projecting the focal proteome onto representative assemblies using miniprot --trans, yielding 13,677 projected loci on *C. macellaria* GCA_052576185.1 (rank 9) and 13,686 on *Protocalliphora azurea* GCA_932274085.1 (rank 8), chosen on contiguity and absence_usable status. All 54 candidates were classified (36 AAic, 2 NTic, and 16 Unknown). Because 51 of the 54 candidates produced self-projections in the rank-9 outgroup, an AAic label under projected models does not establish an independently annotated outgroup gene; instead, AAic calls served as an internal consistency check between evidence tracks, directly revealing the low-complexity filtering artifact described below.

### Low-complexity re-testing of candidates

#### Rationale and initial spot-testing for low-complexity masking artifacts

Comparing the synteny projections against the initial tblastn results revealed an immediate discrepancy: synteny classified 36 of the 54 candidates as coding-syntenic (AAic) in outgroup intervals, yet default tblastn had called 30 of those same 36 genes absent from the corresponding genome, including six AAic calls with bitscore densities of 1.83–1.98 bits/aa (indicative of near-identity). Direct re-testing resolved this discrepancy. Querying the compositionally biased candidate ACRADG_004052 (230 aa; 31% K, 22% E, 15% H) against the *C. macellaria* genome returned no hit under default settings, but disabling masking and compositional adjustment (-seg no -comp_based_stats 0) uncovered a match with 99.13% identity across all 230 residues (E = 1.03 × 10⁻¹¹⁶, 369 bits). In an eight-gene pilot spot test against the sister genome, default tblastn detected orthologs for 3 candidates (ACRADG_000608, ACRADG_002326, and ACRADG_007984) whereas -seg no -comp_based_stats 0 recovered 5 (adding ACRADG_004052 and ACRADG_010236, the latter at 98.73% identity, E = 9.59 × 10⁻³², 119 bits), flipping 2 of 8 calls from absent to present, while three other compositionally biased queries (39% G; 29% A / 18% Y; 56% G) remained absent under both settings. Motivated by this pilot test, we extended the unmasked re-test to all 54 candidates.

#### Unmasked re-testing across Chrysomyinae genomes and refutation rule

All 54 initial candidates were re-searched using tblastn with the parameter pair -seg no -comp_based_stats 0 (query masking off, subject masking off, and compositional score adjustment off) against all seven Chrysomyinae (rank 8) outgroup assemblies in the panel: GCA_049350715.1, GCA_051942615.1, GCA_001735545.1, GCA_048593825.1, GCA_951394005.1, GCA_932274085.1, and GCA_014858695.1. The deposited scripts do not include the segcheck driver, so -evalue, -max_target_seqs and -num_threads for this run are not recorded; the decision threshold and the filter pair are. As expected for unmasked searches of low-complexity queries, runtime increased 3- to 20-fold relative to default searches (1,200–3,600 s per genome for 54 queries), with the largest assembly in the panel (GCA_932274085.1, 885 Mb) requiring 8,683 s compared with 4–821 s across the other six.

Under our pre-specified refutation rule, a candidate was refuted if it returned a hit at E ≤ 1 × 10⁻⁵ in any rank-8 genome under unmasked parameters, as any such match places a homolog outside *Cochliomyia*. Across the seven individual Chrysomyinae genomes, unmasked searches detected homologs for 45, 45, 44, 44, 44, 42, and 41 of the 54 candidates, yielding a combined union of 46 refuted genes and 8 surviving candidates. Because every available genome in the subfamily was tested, this 46-to-8 split is exhaustive for rank 8.

We categorized refutation strength by the number of rank-8 genomes independently returning a hit at E ≤ 1 × 10⁻⁵: strong support (hit in ≥ 6 of 7 genomes) accounted for 43 of the 46 refutations, moderate support (2–5 of 7 genomes) accounted for 2, and single-genome support accounted for 1 (ACRADG_001166 at 52.8 bits, which had previously been flagged as threshold-fragile due to a 49.7-bit Chrysomyinae hit under default settings). Broken down by exact genome count, 39 refutations were supported by all 7 Chrysomyinae genomes, 4 by 6, 1 by 4, 1 by 3, and 1 by a single genome, with recovered bitscores reaching 520 (ACRADG_007267), 493 (ACRADG_004052), and 397 (ACRADG_008391). Grouped by their original classification, apparent species-specific orphans showed the highest refutation rate, with 35 of 37 (95%) refuted and 2 surviving, compared with 11 of 17 (65%) refuted and 6 surviving among the genus-restricted candidates.

All 54 initial candidates are retained in the deposited candidate table alongside per-row diagnostic fields (candidate_status, segoff_verdict, segoff_rank8_bits, segoff_rank8_genome, segoff_n_rank8_genomes_hit, segoff_evidence_strength, aaic_selfhit_risk, threshold_fragile, and short_orf_error_band); none of the eight surviving candidates carries a high self-hit risk or threshold_fragile flag. Because -seg no -comp_based_stats 0 disables query masking, subject masking, and score adjustment simultaneously, this re-test establishes the aggregate impact of low-complexity filtering without partitioning query versus subject effects. This Chrysomyinae re-test was not extended to ranks 9, 7, or 6: the rank-9 *Cochliomyia* comparison affects presence confirmation rather than refutation, while ranks 7 and 6 rely on the DIAMOND proteome track and the outgroup proteome adjudication below.

#### Absence-search calibration

We empirically calibrated the sensitivity floor of our translated genome searches across both positive and negative controls (full protocol in Supplementary Methods). Briefly, 400 conserved single-copy positive controls (Complete single-copy BUSCO diptera_odb12 markers from the focal assembly, mean length 641 aa, sampled at seed 20260809) and 200 composition-matched shuffled negative controls (seed 20260810) were searched using tblastn (BLAST+ 2.15.0) against 68 of the 70 staged target genomes under production settings, applying E-value cutoffs *post hoc* to recorded best-hit E-values so that every threshold on the sweep was evaluated on identical alignments. At E ≤ 1 × 10⁻⁵, median positive-control recovery was 100%, mean per-genome false absence was 0.246% (median 0.000%, maximum 2.75%, and exactly zero in 37 of 68 genomes), and false presence was 0 across 13,600 shuffled-negative comparisons, where the strongest spurious hit anywhere reached E = 6.2 × 10⁻³. This established E ≤ 1 × 10⁻⁵ as our operating threshold: the most permissive cutoff yielding zero false presences, ∼2.7 orders of magnitude below the empirical noise ceiling on a flat region of the recovery curve. Four assemblies recovering < 99% of positive controls were assigned a stricter evidentiary bar requiring secondary profile-HMM confirmation (Supplementary Methods), and overall assembly contiguity showed only a modest correlation with control recovery at this threshold (contig N50 versus recovery Spearman ρ = +0.28, *p* = 0.021, *n* = 68).

Because conserved BUSCO markers are long and slowly evolving, 0.246% represents an upper bound on detection power for conserved proteins rather than an error estimate for short candidate TRGs. A length-stratified benchmark across 2,000 focal proteins searched against the sister *C. macellaria* genome (seed 20260814; Supplementary Methods) yielded 99.55% detectability overall, but 97.52% for proteins shorter than 150 aa, corresponding to a 2.48% false-absence rate in the length class occupied by four of the five candidates. We therefore apply the 2.48% false-absence rate whenever evaluating an individual candidate’s absence, noting that it too is measured on conserved proteins and thus remains a lower bound on the miss rate for rapidly evolving sequences.

### Outgroup proteome adjudication

#### Database composition

We constructed a concatenated outgroup protein database from every staged assembly carrying an annotated *_protein.faa.gz file, rewriting sequence headers to <accession>|<original header> and excluding both *C. hominivorax* assemblies (GCA_051144965.1 and the unannotated GCA_051144935.1). In total, 59 annotated outgroup proteomes contributed 1,658,745 protein sequences, which were indexed using makeblastdb -dbtype prot.

#### Search parameters and filtering regimes

Both blastp runs queried the eight surviving candidate proteins against the 1,658,745-protein database using a permissive reporting cutoff (-evalue 10, -max_target_seqs 20, -num_threads 6, and tabular output format 6 recording qseqid sseqid pident length evalue bitscore qcovs) to allow direct inspection of sub-threshold alignments (Table 5):

**Table 5.**
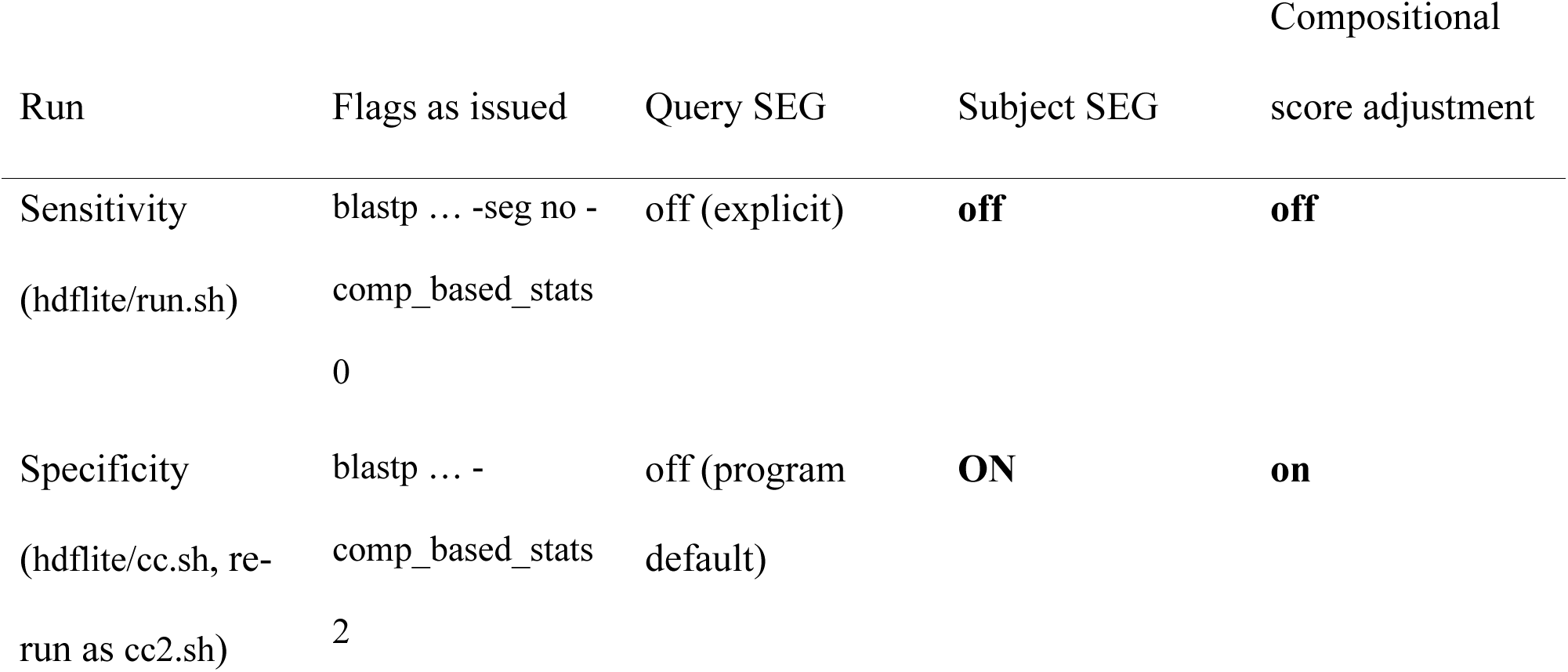
Filtering regimes for the two blastp runs against the 1,658,745-protein outgroup database. SEG is the low-complexity filter. Subject-side masking cannot be disabled independently of composition-based statistics.

| Run | Flags as issued | Query SEG | Subject SEG | Compositional score adjustment |
|---|---|---|---|---|
| Sensitivity (hdflite/run.sh) | blastp … -seg no -comp_based_stats 0 | off (explicit) | **off** | **off** |
| Specificity (hdflite/cc.sh, re-run as cc2.sh) | blastp … -comp_based_stats 2 | off (program default) | **ON** | **on** |

The two blastp runs therefore differ in two coupled factors rather than one: setting -comp_based_stats 2 applies compositional score adjustment while simultaneously enabling subject-side SEG masking, which BLAST+ bundles in the same execution path. (An inline comment in the deposited cc.sh script labels the second run as ‘query SEG ON’; because blastp defaults to -seg no and no -seg flag was passed, the masking in that run acted on the subject database rather than the query.) As an additional profile-based sensitivity check, we also searched the same eight proteins against the 1,658,745-protein FASTA using phmmer (--max -E 10 --domE 10 --cpu 6; HMMER v3.4).

#### Refutation threshold and verdicts

We applied the same a priori refutation threshold of E ≤ 1 × 10⁻⁵ used in the genome searches. Under the fully unmasked, unadjusted run (-seg no -comp_based_stats 0), the best outgroup E-values across the eight candidates were 0.5 (ACRADG_000755), 0.054 (ACRADG_002326), 0.032 (ACRADG_006543), 0.01 (ACRADG_007984, at 25% query coverage in one genome), 3.24 × 10⁻⁴ (ACRADG_006637, one genome), 0.001 (ACRADG_008714, two genomes), 1.53 × 10⁻⁵ (ACRADG_008349, five genomes), and 2.94 × 10⁻⁵ (ACRADG_005962, ten genomes). Under composition correction (-comp_based_stats 2), these best E-values shifted to 1.9, 2.6, 0.23, 6.4, 2.9, 1.6, 0.002, and 8.93 × 10⁻⁶ (across 11 genomes), respectively.

To prevent *post hoc* adjudication, we applied a single uniform decision rule across all eight candidates: refute if and only if the composition-corrected E-value reaches E ≤ 1 × 10⁻⁵ in ≥ 2 independent outgroup genomes, which reproduces all 8 of 8 verdicts. Under this rule, only ACRADG_005962 was refuted, showing consistent outgroup matches across both regimes (E = 2.94 × 10⁻⁵ across 10 genomes unmasked, strengthening to E = 8.93 × 10⁻⁶ across 11 genomes under compositional adjustment). Independent annotation evidence corroborated this call: ACRADG_005962 is a diverged cecropin/sarcotoxin antimicrobial peptide with named orthologs in 11 dipteran genomes (including 52.8% identity to *Drosophila* cecropin A1 and homology to *Calliphora* sarcotoxin-1A), and its NCBI product annotation is sarcotoxin-1A-like.

Conversely, we did not rely on the disappearance of weak hits under -comp_based_stats 2 to rescue any candidate. Two candidates carried sub-threshold hits under the unmasked, unadjusted search that disappeared under -comp_based_stats 2 (ACRADG_008714 shifting from 0.001 in 2 genomes to 1.6 in 0; ACRADG_006637 shifting from 3.24 × 10⁻⁴ in 1 genome to 2.9 in 0). Because that setting changes both subject masking and score adjustment, the disappearance is consistent both with composition-driven hits and with short low-complexity segments masked out of the database. Neither candidate’s retention depends on that distinction, as both hits lay well above the registered floor in the fully unmasked run. The deposited candidate_adjudication.tsv records the pre-correction pass and five_axis_quorum.tsv the post-correction pass, with the basis_correction column labeling the sequential stages.

#### Five-class evidence quorum

Our parent pipeline promotes a candidate family only if it is independently called restricted in ≥ 3 members of the focal complex, preventing single-assembly artifacts from appearing conserved (Athrey *et al*. 2026). Because *Cochliomyia* has genome assemblies for only two species and a single annotation, that rule cannot be applied here. We therefore replaced independent taxa with five pre-specified classes of evidence: a candidate enters the retained set by passing ≥ 3 applicable axes, with Axis 2 mandatory. Axis 5 was promoted to a full quorum axis during Phase 0 once deep individual WGS data were confirmed to exist.

#### Axis 1: Assembly replication

Candidate proteins were searched using tblastn against two additional *C. hominivorax* assemblies (GCA_051144935.1, the second pseudohaplotype; and GCA_004302925.2, an independent NCSU assembly) with -evalue 1e-5 -seg no -max_target_seqs 5 -num_threads 6, pair (-seg no, -comp_based_stats 2 [program default]), against a makeblastdb -dbtype nucl database of the unmasked genome (output 6: qseqid sseqid pident length evalue bitscore qcovs). All 8 of 8 candidates were recovered in both. The NCSU assembly is the primary replication test (different laboratory, insects, and assembler), returning for the five retained candidates (ACRADG_000755, 006543, 006637, 007984, and 008714) alignments with 100.0%, 98.1%, 95.3%, 100.0%, and 100.0% identity at 162, 208, 82.4, 583, and 171 bits and 100%, 96%, 100%, 100%, and 95% query coverage, respectively. Because GCA_004302925.2 carries 4.8% duplicated BUSCOs, it supports locus presence only and no copy-number inference was drawn from it.

#### Axis 2: Mandatory transcript support

Eighteen *C. hominivorax* RNA-seq runs from five independent BioProjects were analyzed: PRJNA608454 (2 runs), PRJNA641284 (6), PRJNA254379 (2), PRJNA1146418 (4), and PRJNA1159025 (4). Twenty-three runs were launched; four (SRR1532681, SRR1532642, SRR11171668, and SRR11171666) were automatically excluded by a zero-mapped alignment guard in the pipeline, preventing failed alignments from being recorded as lack of expression, and the testis run is reported separately (below). Run-level accessions, instruments, layouts, tissues, stages, and BioProject provenance are in Supplementary Table S2; read processing, alignment parameters, and the germline run are in Supplementary Methods.

Detection in a run required ≥ 5 mapped reads over the locus. Axis 2 passed if a gene was detected in ≥ 2 independent BioProjects, including ≥ 1 BioProject outside PRJNA641284 (the USDA-ARS program that produced the annotation under test), ensuring that gene models were not validated solely by the data that generated them. FPKM was computed per run as read count divided by (locus span in kb × mapped reads in millions), where locus span is the full annotated gene span rather than CDS length (e.g., 15.531 kb for ACRADG_000755); it is reported descriptively and was not used as a decision rule.

Across the eight candidates, transcriptional detection (runs detected, BioProjects, non-ARS BioProjects, and maximum FPKM) was as follows: ACRADG_000755 (18/18, 5, 4, 5.00), ACRADG_008714 (18/18, 5, 4, 2.76), ACRADG_006543 (16/18, 5, 4, 1.87), ACRADG_007984 (13/18, 5, 4, 6.21), ACRADG_005962 (7/18, 5, 4, 135.47), ACRADG_006637 (3/18, 2, 1, 0.78), ACRADG_002326 (2/18, 1, 0, 0.28), and ACRADG_008349 (2/18, 1, 0, 6.97) (Table 1). The last two were detected only in PRJNA641284 and failed Axis 2. No comparison is drawn between the retained candidates and these two genes on transcript breadth, since they were excluded by that criterion.

#### Axis 3: Sister-genome ORF congruence

Candidate proteins were searched using tblastn against the soft-masked *C. macellaria* assemblies GCA_052576185.1 (primary) and GCA_052576165.1 (alternate), using the *de novo*-masked genome where available and the Dfam-masked genome otherwise, with -evalue 1e-5 -seg no -max_target_seqs 5 -num_threads 6, pair (-seg no, -comp_based_stats 2 [default]), and output 6 qseqid sseqid sstart send pident length evalue bitscore qcovs. A full-length call required query coverage ≥ 80%, partial was a hit below 80%, and absent was no hit at the threshold. Six of eight candidates had a sister ORF in both assemblies: full-length ACRADG_005962 (93.3% identity, 100% qcov), ACRADG_007984 (80.5%, 95%), ACRADG_008349 (78.4%, 99%), and ACRADG_006637 (66.3%, 100%); and partial ACRADG_002326 (67.2%, 77%) and ACRADG_008714 (71.1%, 32%). ACRADG_000755 and ACRADG_006543 were absent from both sister assemblies, matching their rank-10 focal-tip stratum assignment; for those two genes, 3 of 4 applicable axes is the maximum possible score. Because both absent proteins are < 150 aa, the size class where sister false absence measured 2.48%, their absence in *C. macellaria* carries that empirical uncertainty bound.

#### Axis 4: Calibrated absence robustness

Axis 4 requires that no homolog be detected at the calibrated operating threshold (E ≤ 1 × 10⁻⁵) in either the translated genome searches (including the unmasked Chrysomyinae re-test) or the 1,658,745-protein outgroup proteome adjudication. It is recorded per gene as axis4_absence_robust, and both ACRADG_005962 and ACRADG_008349 failed this axis.

#### Axis 5: Wild-population presence

Read processing and per-base breadth calculations are in Supplementary Methods.

Eight deep individual WGS libraries were processed, selected from a panel of 29 population_WGS_deep runs. Our wild-population analysis rests on four field-collected larvae from three countries (all PRJNA1435109): Belize SRR37579059 (isolate Belize-Maggot-417, 55.7× against the 455 Mb genome) and SRR37579083 (Belize-Maggot-402025, 50.2×), Mexico SRR37579062 (Mexico-Maggot, 82.0×), and Guatemala SRR37579063 (Guatemala-Maggot, 76.5×). Four additional runs were processed but excluded from wild-population claims: SRR37579060, SRR37579061, and SRR37579071 are dated weekly Panama batches (collection dates 2025-12-05, 2025-11-21, and 2025-11-14; isolates Female-Fertile-NWS-fly-<date>) from the COPEG mass-rearing facility that produced the reference assembly’s source animal [the SRA manifest gives only “Panama” and the weekly dates], and SRR33955209 (PRJNA1237801, sample alias Chom_female_parent, isolate J-06) is the female parent of the reference assembly specimen. Because mapping colony reads onto a colony-derived reference does not test for persistence in nature, those four runs were excluded. The reduced-representation GBS panel PRJNA775625 (134 individuals, 11 countries) was excluded in advance at ∼1.7× genome-equivalent coverage.

The Axis 5 threshold was initially set at breadth ≥ 0.90 at ≥ 1× depth in every individual and was refined prior to final scoring after evaluating the empirical depth–breadth relationship. ACRADG_007984 returned a breadth of 0.882 in one Belize larva. Across the matrix, locus breadth correlated with read depth (Spearman ρ = 0.669, *p* = 2.4 × 10⁻⁶; linear fit of breadth on log(depth) yielded *R*² = 0.579), and in that same larva the two loci with the lowest depth (3.95× and 4.71×) were also the two with the lowest breadth, giving a mean residual of −0.0084. Because the 0.882 value reflected lower coverage (∼4.7×) rather than a deletion, the criterion was revised to the depth-aware form: breadth ≥ 0.85 at ≥ 1× in every individual, with the breadth–log(depth) residual reported. All five candidates passed: minimum breadths across individuals were 0.978 (ACRADG_008714), 0.967 (ACRADG_006543), 0.954 (ACRADG_000755), 0.933 (ACRADG_006637), and 0.882 (ACRADG_007984), with mean residuals +0.0028, +0.0054, −0.0049, +0.0051, and −0.0084. Axis 5 confirms that the five loci are conserved in wild populations rather than assembly or strain artifacts.

#### Quorum arithmetic

Axes met and retention verdicts are tabulated per gene in Table 1 and the deposited quorum table. Five of eight candidates cleared the quorum: ACRADG_006637, ACRADG_007984, and ACRADG_008714 at 4 of 4 applicable axes, and ACRADG_000755 and ACRADG_006543 at 3 of 4 (Axis 3 not applicable by stratum). Two failed the mandatory transcript axis (ACRADG_002326, ACRADG_008349) and one was refuted (ACRADG_005962). All summary counts were verified directly from the saved tables: axes_met equals the sum of its boolean columns in every row, the Axis 2 rule reproduces its PASS column, the Axis 5 matrix has 5 genes × 8 runs = 40 rows, and the verdict tally is 5 + 2 + 1 = 8. Across the workflow, progressive filtering narrowed the set from 13,369 annotated genes to 12,429 staged protein-coding genes, 54 initial candidates, 8 survivors after the unmasked re-test, and 5 validated TRGs after the quorum.

#### Homology-detection-failure correction: applicability rule

The pipeline’s abSENSE-style module (hdf_correction.py) fits a bitscore-decay model across outgroups and therefore requires ≥ 2 anchor strata (strata with a detected homolog) to be fitted. Of the 54 initial candidates, 37 had zero anchors and 17 had one (*C. macellaria* at rank 9), so the decay model could not be fitted for any candidate: hdf_prob is empty and hdf_status reads inapplicable (<2 anchor strata; NOT cleared) for all 54 rows, with an added hdf_suspect_note column clarifying that hdf_suspect=False means ‘not testable’ rather than ‘cleared.’ Elsewhere in the proteome, the module operated normally, flagging 3,287 of 12,429 genes (including 748 of 784 at Schizophora). Because rate-decay fitting cannot evaluate genes lacking outgroup anchors, the 1,658,745-protein outgroup proteome search serves as an empirical substitute for that check (Weisman *et al*. 2020; Barrera-Redondo *et al*. 2023).

#### Standing variation at candidate loci

Segregating variation was quantified from the same wild-larval alignments used for Axis 5. For each run, samtools mpileup -f <focal reference> -l <loci.bed> <bam> was executed without additional base-quality or mapping-quality filters, and the resulting pileup was parsed in a deposited Python script. A site contributed only if its pileup depth reached ≥ 5×; at each contributing site, read-start (^.) and read-end ($) markers were stripped, indel length tokens and their inserted or deleted bases were removed, and bases were tallied as non-reference (ACGTacgt) or reference (./,). A site was called variant if the informative total (non-reference + reference) was ≥ 5 and the non-reference allele fraction was ≥ 0.25. Per gene and individual, we report the number of sites at ≥ 5× (sites_cov5), the number of variant sites, and variants per kb normalized as 1,000 × variant sites ÷ sites_cov5 (normalized to the callable footprint rather than locus length so coverage differences do not bias the rate). Because no bcftools/GATK genotype caller or joint multi-sample calling was used, this allele-fraction site count is reported descriptively as a target-conservation metric rather than a population-genetic parameter.

Polymorphism is reported for the wild-only subset (*n* = 4 field-collected larvae). Medians and ranges (variants per kb) are ACRADG_006543 1.62 (1.37–2.25), ACRADG_008714 2.73 (1.88– 5.52), ACRADG_000755 3.33 (0.73–3.93), ACRADG_006637 23.42 (15.76–31.88), and ACRADG_007984 33.50 (26.21–40.77) (Table 4; Fig. 3). One excluded Panama colony batch (SRR37579061) showed zero variant sites across 6,966 callable sites in ACRADG_007984.

#### Protein properties and topology

Signal peptides were predicted using SignalP 6.0 (signalp-6.0i.slow_sequential, 9.07 GB distribution) in slow-sequential mode (--organism eukarya), run locally inside a container Python 3.10 environment with torch 1.13.1 and numpy pinned to < 2 (1.26.4) after staging the model weights from the package’s models/ directory (Teufel *et al*. 2022). Transmembrane topology was predicted independently using TMbed with ProtT5-XL-U50 embeddings on CPU (--no-use-gpu --cpu-fallback), with transformers pinned to 4.40.2 and tiktoken plus sentencepiece installed alongside declared dependencies (Bernhofer & Rost 2022). The TMbed release string is not recorded. These two predictors have independent neural architectures (a six-model transformer ensemble versus a protein-language-model embedding plus CNN) and were run locally on the identical five sequences without transmitting data off local infrastructure. DeepTMHMM was not run because its distributor disabled local execution (biolib refuses machine=‘local’) and the hosted route requires uploading sequences to a third-party server.

Calls agreed across all 5 of 5 candidates (Table 3). ACRADG_006637 (SignalP P(SP) = 0.999863, cleavage site 23–24, site probability 0.9826; TMbed signal-peptide span 1–23, no TM helix) and ACRADG_007984 (P(SP) = 0.999824, cleavage 23–24, probability 0.9767; TMbed SP 1–23 plus one TM helix at residues 267–282, 5 residues from the 287-residue C-terminus) were predicted as secreted, the second with a C-terminal membrane anchor; ACRADG_000755, ACRADG_006543, and ACRADG_008714 were classified as OTHER with P(SP) = 0.000 and no TM segment. On the two positives, both methods placed the cleavage boundary identically between residues 23 and 24, matching the C-terminus of TMbed’s 1–23 span.

Descriptive amino acid composition statistics per candidate (cysteine count and percentage, net charge, %K+R, %D+E, %N+S+T, N-terminal hydropathy, and predicted N-glycosylation sequon counts) are provided in candidate_properties.tsv. Across the six pre-quorum candidates evaluated, N-terminal hydropathy values were +1.16 (ACRADG_007984), +0.88 (ACRADG_006637), +0.16 (ACRADG_008714), −1.07 (ACRADG_002326), −1.26 (ACRADG_000755), and −2.23 (ACRADG_006543), with predicted sequon counts of 6, 3, 2, 3, 0, and 4, respectively. The hydropathy scale and window length, and the sequon-matching regular expression, are not recorded in any deposited script. Hydropathy is reported strictly as a descriptive property because it does not separate the signal-peptide classes on its own (ACRADG_008714 is hydropathy-positive but signal-peptide-negative under both predictors, leaving the threshold in the unsampled interval between +0.16 and +0.88), superseding an earlier internal summary that had provisionally inferred secretion for five of eight candidates from hydropathy scores. Similarly, N-glycosylation sequon counts are biologically relevant only for the two secreted proteins.

### Cross-species expression in *C. macellaria*

The five candidate sequences were searched by a coauthor (S-H.S.) against a *de novo* transcriptome assembled from 93 *C. macellaria* RNA-seq libraries (PRJNA494545, 84 libraries; PRJNA494544, 9 libraries) with the kCombine assembler (Sze *et al*. 2017). The libraries span seven developmental stages (feeding third instar; early and late post-feeding third instar; early pupa; two mid-pupal points; late pupa) at 20, 25 and 30 °C and a fluctuating regime cycling between 20 and 30 °C with a mean of 25 °C, with three biological replicates per stage × temperature combination, plus nine further libraries from development-time selection lines.

Three query sets were searched per gene: the soft-masked genomic locus, the coding sequence, and the protein. Expression values are per-transcript estimates from the assembled transcriptome and are not comparable with the gene-span FPKM reported for *C. hominivorax* in Fig. 1C, which is normalized over the full annotated gene span including introns. The alignment program, filtering parameters and database size for these searches are not recorded in the deposited materials. Per-gene search outcomes are given in Table S13.

### Intrinsic disorder, disordered binding regions, and linear motifs

The five candidate proteins were analyzed with AIUPred v3.1.3 (including its disordered-binding and flexible-linker options), metapredict v3.1.1, the flDPnn v1 and flDPnn3 web servers, ESpritz as reported in the MoRFchibi output, MoRFchibi SYSTEM release 1.0, and DisoRDPbind, and were scanned for short linear motifs against ELM using *gget elm*. For predictors returning a propensity rather than a binary call, residues scoring at or above 0.5 were treated as disordered.

Kyte–Doolittle hydropathy was computed over 12-residue windows, matching the width of the 79 to 90 region, giving 128 windows across the 139-residue ACRADG_006543 sequence. Tool versions, command lines, access dates, per-tool thresholds and the full per-region score tables are given in the Supplementary Methods and Tables S9 to S12.

### Structure prediction

Extraction of multiple sequence alignment depths and benchmarking of ribosomal-protein controls are described in the Supplementary Methods.

All five retained candidates were folded using AlphaFold 3 (v3.0.2, model parameters AlphaFold-beta-20231127, run timestamp 2026-08-20 as recorded in the deposited mmCIF _ma_model_list.model_group_name field; Abramson *et al*. 2024). Execution proceeded in two stages. Stage 1 ran the CPU data pipeline (jackhmmer) against local mirrors of UniRef90 (uniref90_2022_05), MGnify (mgy_clusters_2022_05), and BFD (bfd-first_non_consensus_sequences.fasta), along with the PDB template archive (mmcif_files), totalling 395 GB on disk, with an automated check that halted execution if any per-gene _data.json output was missing or empty. Stage 2 ran GPU inference (--norun_data_pipeline) from the validated cached MSAs, generating 5 diffusion samples per protein at random seed 42 (seed-42_sample-0 through sample-4; 5 samples × 5 genes = 25 sampled models plus 5 top-ranked summary models, or 30 mmCIF files deposited in total) and verifying non-empty .cif output upon completion. The number of recycles, whether templates were used in inference, and the jackhmmer version are not recorded. Prior to folding, all five input sequences were verified against the staged proteome catalog to confirm exact lengths (114, 139, 107, 287, and 120 aa) and sequence identity.

### Statistics

The vast majority of quantities reported in this study are descriptive: exact counts, proportions, per-genome recovery rates, medians, and full ranges. No null-hypothesis significance test is used to identify or retain any candidate gene, no *p*-value gates any quorum axis, and no multiple-testing correction is applied. Similarly, BLAST and HMMER E-value cutoffs represent search operating points calibrated against empirical positive- and negative-control distributions (see Absence-search calibration) rather than formal significance tests.

Four inferential statistics are reported for methodological characterization, none of which determines a candidate’s retention status: (i) a Wilcoxon signed-rank test comparing per-genome positive-control recovery between tblastn and profile-HMM searches across the 19 genomes evaluated by both methods (*p* = 1.3 × 10⁻⁴ at E ≤ 1 × 10⁻¹⁰⁰, whereas recovery is identical at the E ≤ 1 × 10⁻⁵ operating threshold); (ii) Spearman rank correlations relating per-genome recovery to assembly quality metrics (contig N50 ρ = +0.28, *p* = 0.021, *n* = 68; total span ρ = −0.04, *p* = 0.77; scaffold count ρ = −0.21, *p* = 0.090; phylogenetic rank ρ = +0.57, *p* = 3.8 × 10⁻⁷ at E ≤ 1 × 10⁻⁵⁰) and repeat-masked fraction to contiguity (ρ = 0.38, *p* = 0.002); (iii) the Axis 5 coverage relationship between locus breadth and sequencing depth (Spearman ρ = 0.669, *p* = 2.4 × 10⁻⁶; linear fit of breadth on log(depth) *R*² = 0.579, mean residual −0.0084 in the low-depth Belize larva), which motivated the depth-aware ≥ 0.85 breadth threshold; and (iv) bootstrap confidence intervals on the crown *Cochliomyia* divergence estimate (2,000 replicates of the median path-length ratio, ±0.15 Mya), which reflect gene-sampling variance rather than calibration uncertainty.

Finally, we note two statistical caveats regarding error propagation across our workflow. First, computing a joint false-absence probability across *k* outgroup genomes as 0.0248^k^ assumes independence among assemblies, which is partially violated in practice because individual fast-evolving markers fail repeatedly across multiple genomes (one BUSCO control accounted for 12 of 67 total misses in our calibration panel). Second, while our five-class quorum integrates distinct biological datasets, its alignment-based components (Axes 1, 3, and 4, plus the AlphaFold3 MSA depth check) are all seeded from the same focal protein queries and therefore share a common sensitivity ceiling for extreme sequence divergence.

## Supporting information

Supplementary Methods and Results

## Supplementary Materials

Supplementary Methods Figs. S1 to S8 Tables S1 to S13 Supplementary References

## Author contributions

Conceptualization, G.A.; Methodology, G.A., M.K.A., S-H.S.; Software, G.A., S-H.S.; Formal analysis, G.A., M.K.A., S-H.S.; Investigation, G.A., M.K.A.; Resources, J.J.P., A.M.T.; Data curation, G.A., S-H.S.; Writing – original draft, G.A., M.K.A.; Writing – review and editing, G.A., M.K.A., J.J.P., S-H.S., A.M.T., P.E.K.; Visualization, G.A., M.K.A.; Supervision, G.A.

## Data and materials availability

All data needed to evaluate the conclusions in the paper are present in the paper and/or the Supplementary Materials. The focal *C. hominivorax* assembly is GCA_051144965.1; comparison *C. hominivorax* assemblies are GCA_051144935.1 and GCA_004302925.2; and *C. macellaria* assemblies are GCA_052576185.1 and GCA_052576165.1. The accession-level composition of the 67-assembly absence panel is provided in Table S1, and every sequencing run analyzed is listed in Table S2. The deposited data archive, containing summary result tables, figures, 30 AlphaFold 3 structural models, pipeline scripts, the parent pipeline archive, 14 provenance manifests, candidate sequences, and a corrections log recording all superseded intermediate values and withdrawn analyses, is available at https://doi.org/10.5281/zenodo.24729014. Analysis code is archived at https://doi.org/10.5281/zenodo.24729271.

