## Supplementary Methods and Results for "Taxonomically restricted genes in the New World screwworm as candidate species-specific control targets"

#### Table of Contents


---

##### Contents

**Supplementary Figures**

| | Title | Source file |
| --- | --- | --- |
| Fig. S1 | The low-complexity masking correction | masking_artifact.png |
| Fig. S2 | Phylostratum assignment and candidate length distribution | phylostratum_and_length_S6.png |
| Fig. S3 | Absence-search calibration across 68 panel genomes | absence_calibration_recovery.png |
| Fig. S4 | Crown *Cochliomyia* divergence dating and length-stratified detectability | cochliomyia_dS_distribution.png |
| Fig. S5 | Host-insect contamination screen of the 32 panel Tachinidae | tachinid_contamination_screen.png |
| Fig. S6 | Repeat-masking quality control across the absence panel | repeat_content_qc.png |
| Fig. S7 | BUSCO completeness and duplication across the *Cochliomyia* focal clade | busco_focal_clade.png |
| Fig. S8 | Expression of the *C. macellaria* ortholog of ACRADG_006637 across development and temperature | figS8_cmac_006637_expression.png |

**Supplementary Tables**

| | Title | Source file |
|---|---|---|
| Table S1 | Accession-level composition of the 67-assembly absence panel | TableS1_absence_panel.tsv |
| Table S2 | Sequencing runs used for transcript, testis and population evidence | TableS2_sequencing_runs.tsv |
| Table S3 | All 54 phylostratigraphic candidates with re-test verdicts | 04_results_tables/trg_candidates.tsv |
| Table S4 | Five-class evidence quorum, per candidate and axis | 04_results_tables/five_axis_quorum.tsv |
| Table S5 | Signal-peptide and transmembrane topology predictions | 04_results_tables/signalp_tmbed_topology.tsv |
| Table S6 | Per-individual standing variation at the candidate loci | 04_results_tables/target_variation.tsv |
| Table S7 | AlphaFold3 MSA depth, candidates and ribosomal-protein controls | 04_results_tables/msa_depth_control.tsv |
| Table S8 | Corrections notice — every value superseded during manuscript preparation | 04_results_tables/CORRECTIONS.md |
| Table S9 | Intrinsic-disorder predictions for the five candidate proteins | this document |
| Table S10 | Regional disordered-binding scores in ACRADG_006543 | this document |
| Table S11 | MoRFchibi peak statistics across the five candidates | this document |
| Table S12 | Retained ELM motif counts and best-supported classes | this document |
| Table S13 | *C. macellaria* transcriptome search outcomes per candidate | this document |

---

### Supplementary Figures

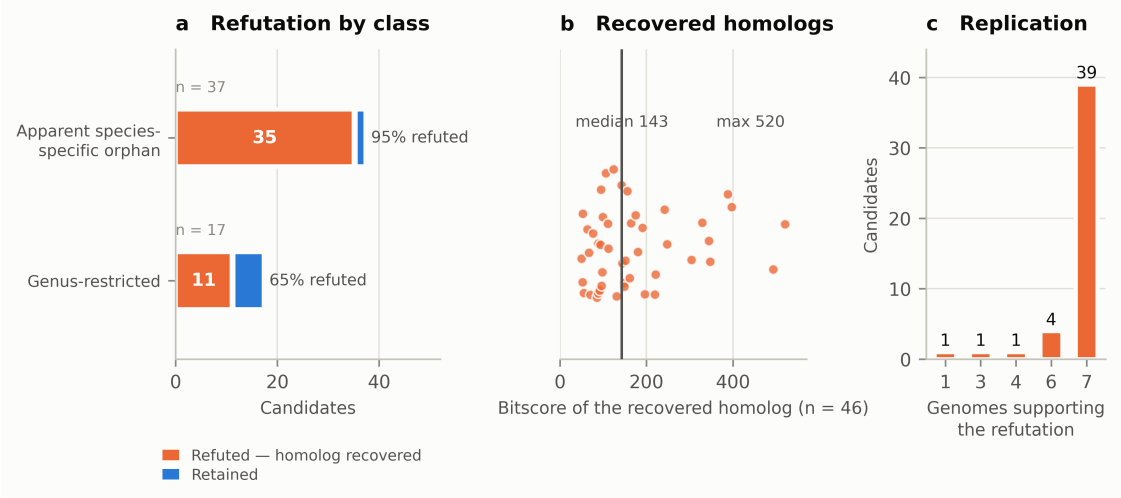


**Fig. S1. The low-complexity masking correction.** (**a**) Refutation by original restriction class when masking is disabled on both sides of the comparison. (**b**) Bitscores of the recovered homologs (n = 46). (**c**) Number of Chrysomyinae genomes independently supporting each refutation.

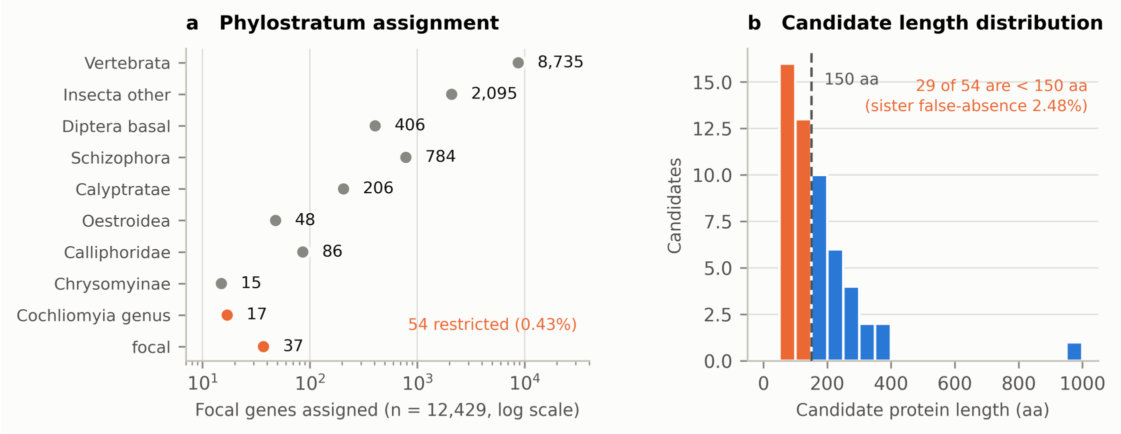


**Fig. S2. Phylostratum assignment and candidate length distribution. (a)** Number of the 12,429 staged focal proteins assigned to each rank of the ten-rank phylostratigraphic ladder, from *Cochliomyia* to Vertebrata (log scale). The two restricted ranks are highlighted: 37 proteins assigned focal (apparently *C. hominivorax*-specific) and 17 to the genus, 54 in total, or 0.43% of staged proteins. **(b)** Protein length distribution of those 54 candidates. Twenty-nine (54%) are shorter than 150 aa, the class in which measured sister-genome false-absence is 2.48% rather than the 0.246% rate measured on 641-aa conserved markers — the candidate set is concentrated exactly where alignment-based detection is weakest. *This figure replaces an earlier version whose third panel attributed the 46-of-54 refutation to the* query *low-complexity filter alone; the re-test disabled masking on both the query and the subject side and does not partition the effect between them (main text §2.1). That result is now Figure 3.*

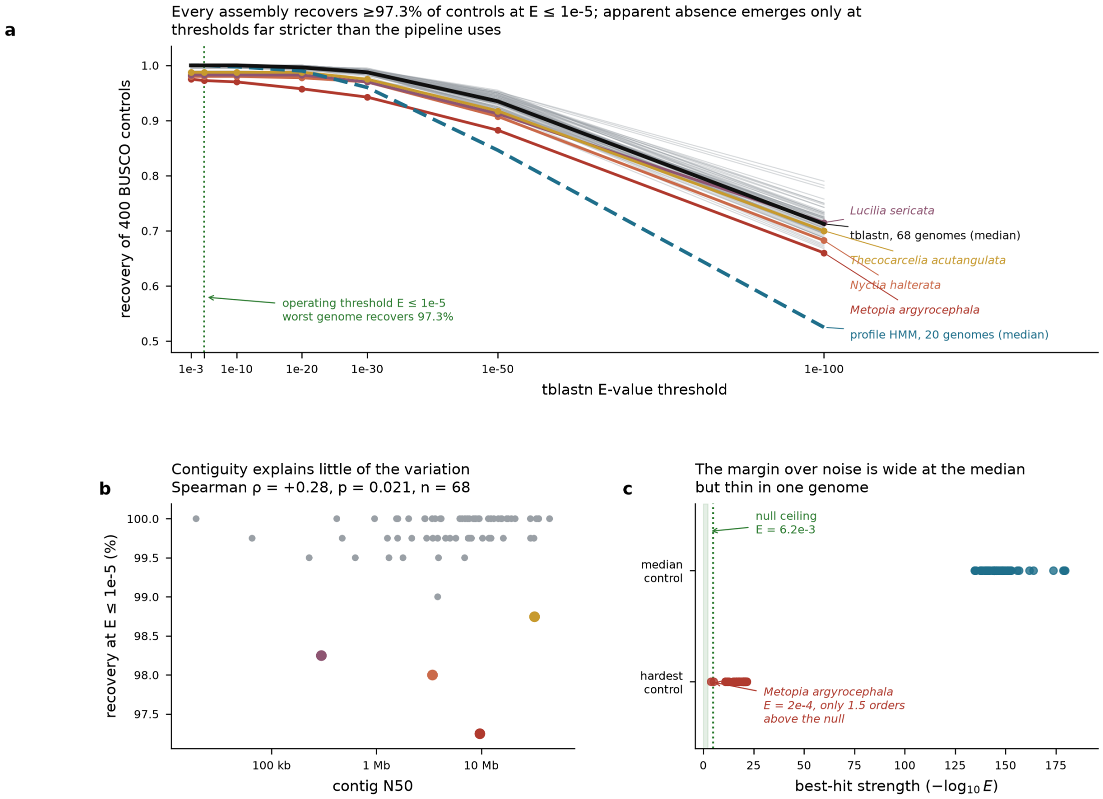


**Fig. S3. Absence-search calibration across 68 panel genomes. (a)** Recovery of 400 conserved single-copy positive controls (mean length 641 aa) as a function of the tblastn E-value threshold, one grey line per panel genome, with the 68-genome median in black and the four weakest genomes named. The dotted vertical line marks the operating threshold used throughout this study, $E \leq 1 \times 10^{-5}$, at which the *worst* genome in the panel still recovers 97.3% of controls. Apparent absence emerges only at thresholds orders of magnitude stricter than the one the pipeline uses. The dashed blue line is the median of a profile-HMM search over 20 genomes, shown for comparison; it is less sensitive than tblastn across the whole range and was not used for absence calls. **(b)** Recovery at $E \leq 1 \times 10^{-5}$ against contig N50. Contiguity explains little of the between-genome variation (Spearman $\rho = +0.28$, $p = 0.021$, $n = 68$), so assembly fragmentation is not the dominant source of missed controls; the four genomes named in (a) are coloured identically here. **(c)** Best-hit strength ($-\log_{10} E$) for the median control and for the hardest control in the panel. The margin over the shuffled-negative null ceiling ($E = 6.2 \times 10^{-3}$, dotted line) is wide at the median but thin in *Metopia argyrocephala* ($E = 2 \times 10^{-4}$, 1.5 orders above the null) — the single genome where a marginal call would be least safe. Zero false presences were observed in 13,600 shuffled-negative opportunities.

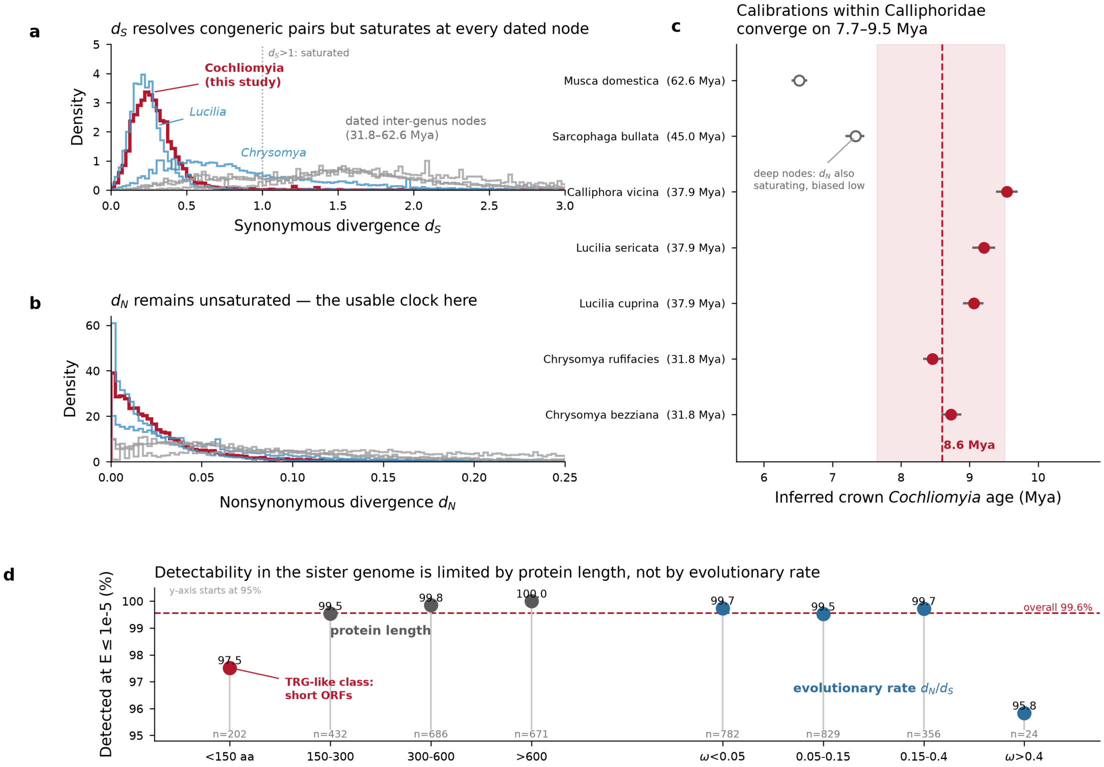


**Fig. S4. Crown *Cochliomyia* divergence dating and length-stratified detectability. (a)** Distribution of synonymous divergence (*d*S) for 1:1 orthologs at the crown *Cochliomyia* node (red) against congeneric comparisons in *Lucilia* and *Chrysomya* (blue) and dated inter-genus nodes spanning 31.8–62.6 Mya (grey). *d*S resolves congeneric pairs but is saturated (*d*S > 1) at every dated node, so it cannot carry the calibration. **(b)** The same comparisons in nonsynonymous divergence (*d*N), which remains unsaturated and is therefore the usable clock here. **(c)** Crown *Cochliomyia* age inferred independently from each calibration node. The five calibrations that sit within Calliphoridae converge on 7.7–9.5 Mya (shaded), with a point estimate of 8.6 Mya (dashed line). The two deep nodes (*Musca domestica*, *Sarcophaga bullata*; open circles) return younger estimates because *d*N is itself beginning to saturate at that depth and is biased low; they are shown for completeness and excluded from the estimate. **(d)** Sister-genome detectability at $E \leq 1 \times 10^{-5}$, stratified by protein length (grey/red) and by evolutionary rate *d*N/*d*S (blue). Detectability is limited by length, not by rate: proteins under 150 aa are recovered 97.5% of the time (n = 202) against an overall rate of 99.6%, while even the fastest-evolving quartile ($\omega > 0.4$) is recovered 95.8% (n = 24). Four of the five retained candidates fall in the < 150 aa class, so the 2.48% false-absence rate for that class — not the 0.246% headline rate for 641-aa markers — is the figure that governs them.

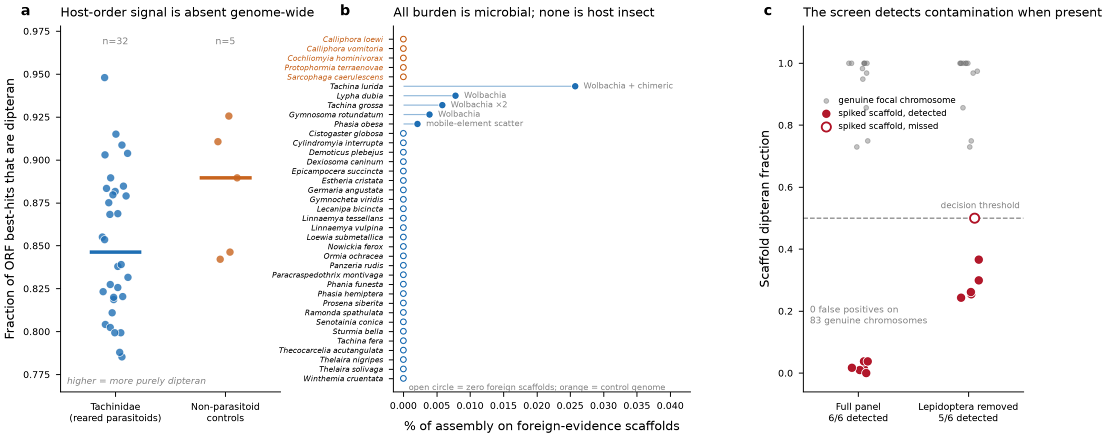


**Fig. S5. Host-insect contamination screen of the 32 panel Tachinidae.** Tachinidae are endoparasitoids reared from host insects, so their assemblies can co-assemble host DNA; an undetected host scaffold would create a spurious homolog and a false refutation. **(a)** Fraction of ORF best-hits that are dipteran, genome-wide, for the 32 panel Tachinidae (blue) and five non-parasitoid control genomes (orange). Horizontal bars are group medians. No host-order signal is present genome-wide in either group. **(b)** Percentage of each assembly falling on scaffolds with foreign evidence. Open circles are genomes with zero foreign scaffolds (27 of 32 Tachinidae and all five controls); the five Tachinidae with any burden carry *Wolbachia*, a *Wolbachia*-chimeric scaffold, or mobile-element scatter — all microbial, none host-insect. Six scaffolds totalling 385,008 bp (0.0018% of screened sequence) were excluded. **(c)** Method validation. Six synthetic lepidopteran scaffolds were spiked into the focal genome: 6 of 6 were detected against the full reference panel, and 5 of 6 with Lepidoptera removed from the panel, the missed scaffold sitting exactly at the 0.5 decision threshold. Zero false positives were called on 83 genuine focal chromosomes.

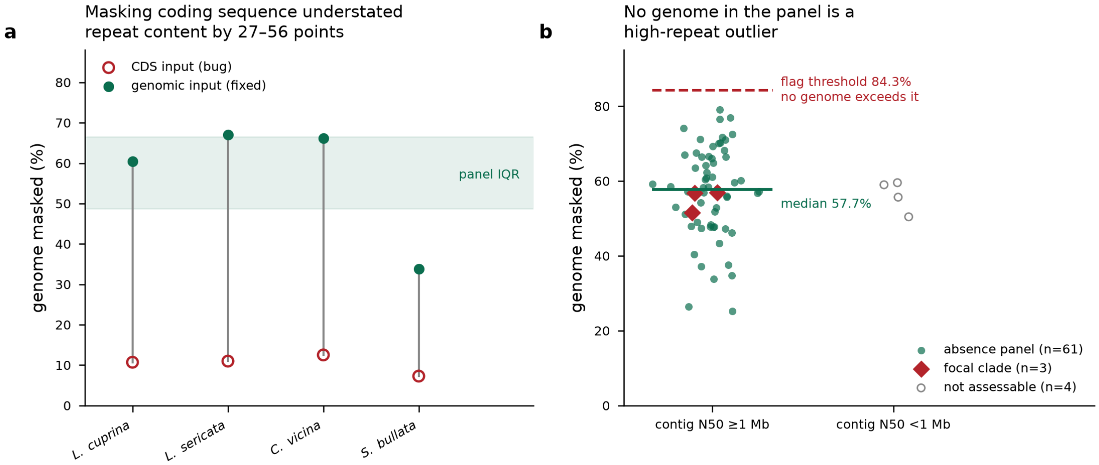


**Fig. S6. Repeat-masking quality control across the absence panel.** **(a)** A masking run that was given coding sequence rather than genomic sequence as input understates repeat content by 27–56 percentage points (open red circles, CDS input; filled green, genomic input), against the panel interquartile range (shaded). This failure mode was caught and corrected before any absence call; all masking reported here uses genomic input. **(b)** Masked fraction for the 61 assessable absence-panel genomes against the high-repeat outlier flag threshold (median + 1.5 × IQR, 84.3%). No genome in the panel exceeds the threshold, so no absence call rests on a genome whose repeat content is anomalous. The three focal-clade genomes (red diamonds) sit at or just below the panel median of 57.7%. Four genomes with contig N50 < 1 Mb were not assessable under this flag and are shown separately.

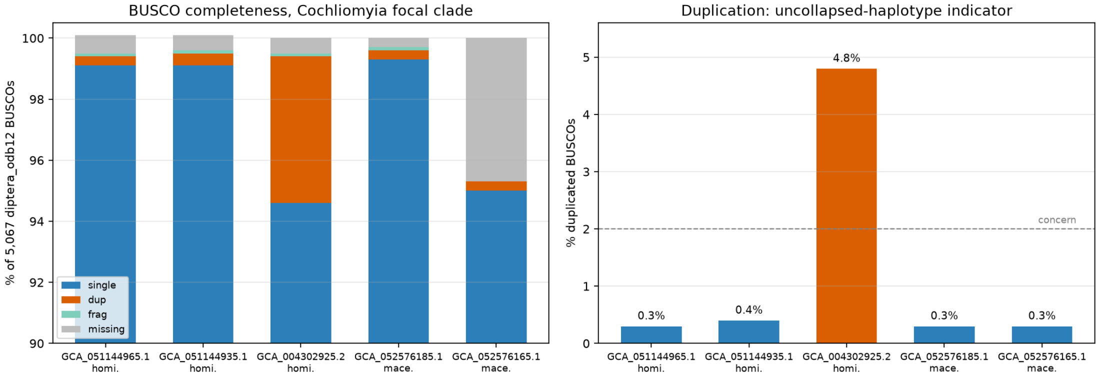


**Fig. S7. BUSCO completeness and duplication across the *Cochliomyia* focal clade. (left)** Completeness against the 5,067-gene diptera_odb12 set for the five *Cochliomyia* assemblies used in this study. The focal assembly GCA_051144965.1 is 99.1% single-copy. Note the truncated y-axis (90–100%), chosen to make the small differences between assemblies legible. **(right)** Percentage of duplicated BUSCOs, an indicator of uncollapsed haplotypes. Four of the five assemblies sit at 0.3–0.4%. GCA_004302925.2 is an outlier at 4.8%, above the 2% concern line; uncollapsed haplotypes inflate *presence* calls rather than absence calls, so this assembly cannot produce a false refutation, but it is identified here because it is the one genome in the focal clade whose duplicated fraction would need to be accounted for in any paralogy argument.

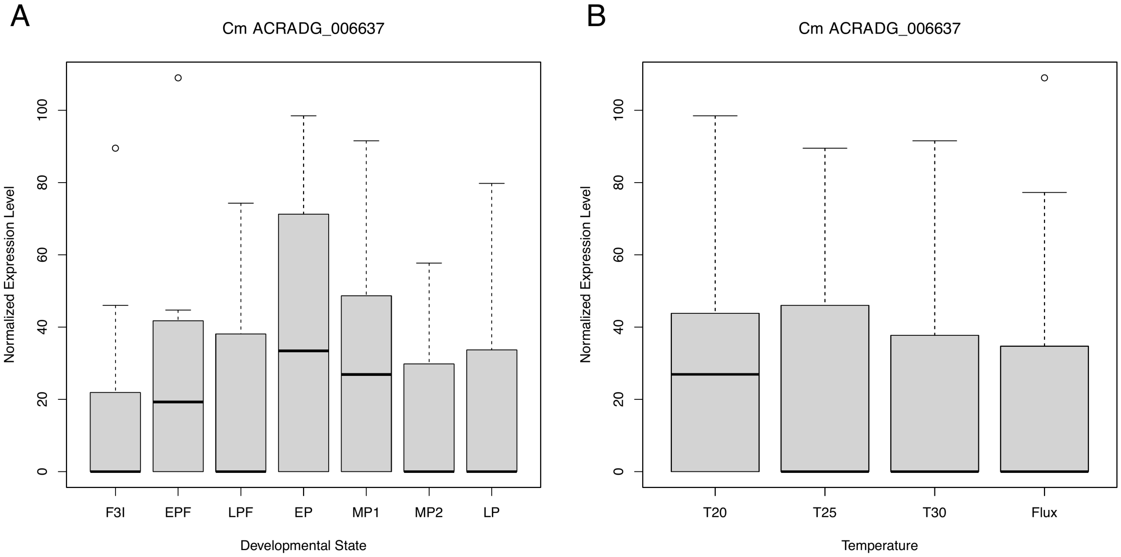


**Fig. S8. Expression of the *C. macellaria* ortholog of ACRADG_006637 across development and temperature.** (**A**) Developmental stage. (**B**) Rearing temperature. Each panel summarizes the same 93 libraries split two ways, so the two panels are marginal views of one crossed design rather than independent comparisons. (left) Normalized expression of the *C. macellaria* ortholog of ACRADG_006637 across seven developmental stages: F3I, feeding third instar; EPF, early post-feeding third instar; LPF, late post-feeding third instar; EP, early pupa; MP1 and MP2, mid-pupal points approximately one third and two thirds through development; LP, late pupa. (right) The same values across rearing temperature: constant 20, 25 and 30 °C, and Flux, a regime fluctuating between 20 and 30 °C with a mean of 25 °C. Boxes show the interquartile range and the heavy line the median. In every group the lower quartile is zero, and the median is zero in four of the seven stages and three of the four temperature regimes. No statistical test was applied and group sizes are not shown, so the figure documents detection across the life cycle rather than differential expression. Values are per-transcript estimates from the *C. macellaria* assembly and are not comparable with the gene-span FPKM reported for *C. hominivorax* in Fig. 1c.

#### Notes on the supplementary figures

Figure S2 was rebuilt for this manuscript (see its legend); the rest are reproduced as generated during the analysis.

### Supplementary Methods

Supporting the Materials and Methods of *Five taxonomically restricted genes in the New World screwworm as candidate species-specific control targets*.

#### Staging, integrity verification and dated ladder

*(Supports §2.)*

#### 2A.1 Provenance of the focal-clade assemblies, staging and integrity verification

Provenance of the four comparison assemblies: GCA_051144935.1 (USDA-ARS, isolate Jam-Pan-F1, whole body, Panama: Pacora, BioSample SAMN48703011, PacBio CCS, HiFiASM v. 0.24.0-r702); GCA_004302925.2 (ASM430292v2, North Carolina State University, isolate J06 Research Colony, whole embryo, BioProject PRJNA438970, BioSample SAMN08737030, PacBio, CANU v. 1.4 + Arrow v. 2.1.0, released 2022-11-18); GCA_052576185.1 (Cmac_reference.fasta, USDA-ARS, isolate Kerr-NC-F1, male whole body, adult, USA: Kerrville, Texas, BioProject PRJNA1254291, BioSample SAMN47485997, PacBio Sequel IIe, Hifiasm v. 0.19.8, released 2025-09-12); GCA_052576165.1 (Cmac_hap2.fasta, same isolate and BioSample, BioProject PRJNA1254290).

All assemblies and, where present, protein, CDS and GFF3 files were retrieved from the NCBI FTP tree with curl (3 attempts, --retry 2, 30 s connect timeout, stall abort at --speed-time 180 --speed-limit 10240) and verified against each assembly’s own md5checksums.txt. **128 assemblies / 27.12 GB were staged and 308 of 308 files passed MD5 verification with zero failures**; the staging manifest records verdict=PASS and md5_status=ALL_PASS for **128 of 128** rows. **Sixty** staged assemblies carry a protein FASTA. Sequence-level completeness was confirmed independently with seqkit stats; all 83 cases of observed-greater-than-expected span were explained (organelle additions of 15,900–20,134 bp, e.g. 16,023 bp for the focal mitochondrion CM118047.1; GRCh38 alt/patch scaffolds).

#### 2A.2 Dated ladder construction and taxonomy

A **59-row outgroup ladder** spanning tiers T1–T7 was placed on one timescale (T1 = 3, T2 = 2, T3 = 5, T4 = 13, T5 = 6, T6 = 21, T7 = 9 rows). Node ages and phylogenetic placement follow Wiegmann *et al.* 2011, Narayanan Kutty *et al.* 2019 and Yan *et al.* 2021, with dated nodes taken from Beza-Beza *et al.* 2026 [NEW REF: Beza-Beza C *et al.* 2026, *Systematic Entomology* 51:e70018, 711 nuclear loci, MCMCtree, 4 fossil calibrations — DOI not recorded in the deposited package]. Ages were digitised from that study’s Fig. 3 and validated against the single text-stated node to 0.2 Myr, so a ±0.5 Myr measurement error rides on top of the published CIs. Synteny comparisons were restricted to a **35 Mya cutoff** — the upper 95% CI bound of crown Chrysomyinae (31.8 Mya, CI 28.3–35.2) and therefore the deepest node at which every comparandum remains inside the subfamily containing the restriction node — giving **10 usable ladder rows across T1–T3** and synteny=yes for ranks ≥ 8 (12 catalog rows). Deep T7 order ages are contested by ~100 Myr in the literature and are used only as search-sensitivity floors, never quoted as measurements.

---

#### Repeat masking

#### 3.1 De novo library construction

The focal genome (83 sequences, 455,558,104 bp) was indexed with BuildDatabase (RepeatModeler 2.0.9) and **RepeatModeler 2.0.9** was run as RepeatModeler -database Chom -threads 40 -LTRStruct (search engine rmblast, random seed **1786284889**; bundled dependencies TRF 4.10, RECON 1.10, RepeatScout 1.0.7, RepeatMasker 4.2.4, RepeatAfterMe 0.0.7; LTR pipeline GenomeTools 1.6.5, LTR_Retriever, Ninja 1.00, MAFFT 7.526, CD-HIT 4.8.1) (Flynn *et al.* 2020). The run completed in **37 h 25 min 24 s** and produced **677 de novo families**; round 5 alone ran 24 h 02 min 41 s (22,960,476 comparisons, 214,379 HSPs, 21,889 RECON families, 304 discovered). Structural LTR detection found no LTR elements. The run printed its standard success banner while RepeatClassifier had in fact failed in 1 s on a FAMDB_DIR misconfiguration; classification was re-run standalone after setting --env FAMDB_DIR=/usr/local/bin together with the famdb data bind, verified by famdb.py info returning Dfam 3.0.0 format, 2026-05-28. The container manifest records rmblast 2.17.0 and the run-state card rmblast 2.17.1+; the run logs record rmblast 2.17.1, which is the version executed. The manifest entry is stale.

#### 3.2 Protein screen of unclassified families

Of the 677 families, **443 (65%) were #Unknown**. Because an unclassified multi-copy family is indistinguishable from a lineage-restricted multi-copy *gene* family, and masking with such a family would silently delete exactly the class of gene this study hunts, all 443 were screened for protein-coding evidence before any of them entered a masking library; the **234** confidently classified families were not screened.

Three blastx searches of the 443 consensus sequences were run at **E ≤ 1e-3** with -max_target_seqs 20 (SwissProt and repeatpeps.lib) or -max_target_seqs 50 (focal proteome), 8 threads, output format 6 with qlen slen qcovhsp stitle, against (i) SwissProt (uniprot_sprot.fasta), (ii) the TE protein library repeatpeps.lib (**18,011** TE proteins, PROT-Dfam_4.0) and (iii) the focal proteome (**23,768** records). A fourth step was added mid-track because 13 families matched focal proteins with zero SwissProt homology — simultaneously the TRG signature and the signature of a TE that has colonised gene models: all **410** matched focal proteins were themselves searched with blastp at **E ≤ 1e-5**, -max_target_seqs 5, against repeatpeps.lib and SwissProt, and **13 of 410** partners carried TE homology, which split the class.

A family was flagged probable_gene under either of two pre-registered routes. **Route A**: best SwissProt hit **E ≤ 1e-10** with **≥ 25% union query coverage** (merged HSP intervals over consensus length, deliberately not per-HSP qcovhsp, which would pass a TE carrying one short protein-like motif), better than its best repeatpeps.lib hit, and a non-TE description (TE keyword list recorded in full in denovo_screen_note.md). Ten families cleared E ≤ 1e-10 and the coverage floor then rejected one of them (rnd-1_family-19, 14.7% union coverage, retained in the library as ambiguous); the nine Route-A flags span **31.9–94.4%** union coverage, 8 of 9 at ≥ 48%. **Route B** (no SwissProt evidence, positive TRG signature): zero SwissProt homology, matches **≥ 3 distinct focal gene loci**, **zero** focal partners with TE-protein homology, and **≤ 15 copies** in the RepeatModeler seed alignment; exactly one family qualified (rnd-1_family-74, 8 seed copies, 19 distinct uncharacterised loci ACRADG_006670–ACRADG_006676).

Verdicts were **418 probable_TE / 15 ambiguous / 10 probable_gene**. **Fifteen families were excluded** from the masking library — the 10 probable_gene plus 5 ambiguous families that would each have masked ≥ 3 distinct focal gene loci on zero TE evidence — under a pre-registered asymmetric error preference: retaining a gene family in the mask deletes candidates unrecoverably, whereas leaving 15 families unmasked at most admits a few TE-derived ORFs that later stages are built to catch. All 15 are preserved in chom_denovo_excluded.fa, so the decision is auditable and reversible. Only **1 of 443** Unknown families had any hit to the TE protein library (rnd-5_family-342, Polinton/Maverick, E = 2.1e-95; retained as a TE).

#### 3.3 Library choice, masking runs and QC

The reference library was chosen on measured evidence, not convention. Dfam 4.0 was staged (dfam40.0.h5, dfam40.curated.consensus.0.h5 and the two uncurated consensus partitions, from https://www.dfam.org/releases/current/families/FamDB/) and two candidate libraries were calibrated on an identical 2,962,866 bp test region of the focal genome (Storer *et al.* 2021; Tempel 2012): Dfam -species diptera (curated only, **895 families**) returned masked fraction 8.73% and **interspersed repeat content 0.69%** and was **rejected as implausible for a 455 Mb blowfly genome**, whereas the full Oestroidea clade export concatenated with Diptera curated families (dipteran_masking.lib, **76,957 families**, de-duplicated by header ID) returned masked fraction 41.24% and **interspersed content 28.67%** and was adopted. All **1,079** Dfam families for *C. hominivorax* are uncurated, so -species diptera discards every screwworm-specific family — a 41-fold understatement that would have let TE-derived ORFs flow into the candidate set as false novel genes (cf. Bayer *et al.* 2018; Baril *et al.* 2024). -species diptera was registered as a hard exclusion for this project.

Soft-masking used **RepeatMasker 4.2.4** as RepeatMasker -pa <threads> -lib <library> -xsmall -gff -dir <out> <genome> (never hard-masked, so coding sequence inside repeat-rich regions remains detectable). Two passes were run on the focal and sister genomes: a first pass with dipteran_masking.lib and a second with chom_denovo_screened.lib = 234 classified de novo + 428 retained Unknown + 76,957 Dfam = **77,619 sequences** (zero duplicate IDs, zero empty records, all 15 excluded IDs confirmed absent), written to a separate output tree so the first-pass results survived for comparison. Each second-pass genome ran at 4 threads under nice -n 19 ionice -c3 with a load gate, taking ~22 h.

Masked fractions from RepeatMasker’s own .tbl output were **51.58%** (234,961,231 / 455,558,104 bp) for the focal genome and **56.84%** (315,240,284 / 554,643,853 bp) for the sister under Dfam only, rising to **52.51%** (239,222,952 bp) and **57.51%** (318,990,176 bp) with the screened de novo library — increments of **+0.94 percentage points / 4,261,721 bp** and **+0.68 points / 3,749,892 bp** computed from base counts. (Bar labels of +0.93 / +0.67 on the deposited comparison figure are a double-rounding artifact of subtracting already-rounded percentages; the base-count values are authoritative.) Class-resolved deltas show the increment is concentrated where it matters: interspersed repeat annotation rises by **+7,168,873 bp** (focal) and **+7,285,049 bp** (sister), of which **+5,579,199** and **+4,761,545 bp** are *Unclassified*, while small-RNA annotation falls by 1,237,992 and 2,242,683 bp and satellites by 343,815 and 288,633 bp — i.e. sequence is being reclassified as well as newly covered. Both masks are of the primary haplotypes only; the sister alternate haplotype GCA_052576165.1 has a Dfam-only mask and was already excluded from standalone absence calls.

Full-panel masking of the remaining outgroups was cancelled on measured grounds and replaced by a subsampled QC estimate. Throughput was **102 s/Mb at 4 threads**, leaving 45,870 Mb across 64 genomes ≈ 54 days at the throttled setting; and soft-masking had already been **proven** sensitivity-neutral for tblastn (§6.4), so masking the outgroups changes no absence call. The replacement computes masked fraction on a deterministic **50 Mb** window per genome, truncated mid-contig to exactly the target, with inputs toupper()-normalised because submitter masking is inconsistent across the panel (the focal assembly arrives 0.00% lowercase, the Tachinid GCA_982382475.1 39.92%). Genomes already fully masked kept their exact genome-wide values. In total **68 genomes** have a masked fraction — **61** by subsample and **7** exact, one run each, no genome measured twice.

A pre-registered high-repeat outlier rule (masked fraction $>$ median + 1.5 × IQR, absolute floor 0.60) was applied to the **64 assessable** genomes (contig N50 $\geq$ 1 Mb, genomic input): median **57.70%**, threshold **84.26%**, observed maximum **79.04%** (*Pollenia angustigena*). **Zero genomes were flagged**, so no absence call carries a raised evidence bar for repeat content. Four genomes are reported as **not_assessable** rather than low (*Lucilia caesar*, *Phasia obesa*, *P. hemiptera*, *Senotainia conica*; contig N50 $<$ 1 Mb, where masked fraction measures contiguity rather than repeat content, Spearman $\rho = 0.38$, $p = 0.002$ across the subsampled panel). An input-selection defect was found and corrected during this QC: a ls *_genomic.fna.gz | head -1 glob had consumed *_cds_from_genomic.fna.gz for four annotated assemblies, understating repeat content by 27–56 percentage points (GCF_022045245.1 10.71%→**60.39%**; GCF_015586225.1 10.99%→**67.02%**; GCF_958450345.1 12.52%→**66.11%**; GCA_005959815.1 7.28%→**33.86%**). The fix excludes cds_from and rna_from from the glob *and* refuses to run if the resolved path still matches either or if the subsample is under 1 Mb; each re-run read 50,000,000 bp from 1 sequence. The focal clade was unaffected (coverage exactly 1.000 against catalog genome length for all three assemblies).

---

### Contamination screening and assembly completeness

#### 4.1 Focal query set

Because a contaminant ORF in the focal annotation would present as a perfect *Cochliomyia*-restricted gene, the query set was screened before discovery. All **23,768** focal protein records and all **83** focal scaffolds were compared with **DIAMOND 2.1.9** (`diamond blastp --very-sensitive --max-target-seqs 5 -f 6`, 32 threads) against (i) a microbial and fungal panel of **72,699** proteins from 21 RefSeq proteomes (*Wolbachia pipientis*, *Rickettsia conorii*, *Spiroplasma citri*, *Cardinium hertigii*, *Arsenophonus apicola*, *Ignatzschineria larvae*, *Providencia stuartii*, *Proteus mirabilis*, *Morganella morganii*, *Serratia marcescens*, *Klebsiella pneumoniae*, *Escherichia coli*, *Pseudomonas aeruginosa*, *Acinetobacter baumannii*, *Staphylococcus aureus*, *Enterococcus faecalis*, *Bacillus subtilis*, *Lactococcus lactis*, *Vagococcus carniphilus*, *Saccharomyces cerevisiae*, *Candida albicans*) at **E ≤ 1e-10**, and (ii) an arthropod reference of **71,422** proteins (*Drosophila melanogaster* GCF_000001215.4, *Lucilia cuprina* GCF_022045245.1, *Calliphora vicina* GCF_958450345.1) at **E ≤ 1e-5** (Steinegger & Salzberg 2020; Astashyn *et al.* 2024).

**23,607 of 23,768 (99.3%)** focal proteins have a dipteran homolog. **Zero** proteins score higher against a microbe than against Diptera and **zero** have a microbial hit without an arthropod hit, so the exclusion list is **empty**. Of 8,104 proteins with any microbial hit at E ≤ 1e-10, 2,625 are bacterial; these are conserved-core homologies, not contamination. The 162 *Wolbachia* alignments (maximum 80.1% identity) each have a stronger dipteran hit. Maximum identity to any bacterium is 77.1% (*Rickettsia conorii*, whose *Calliphora vicina* hit scores 441 vs 251 bits) and to any microbe 96.1% (*S. cerevisiae*, ribosomal/housekeeping). The 69 gene-free scaffolds (4,978,493 bp, 1.1% of the assembly) yielded only 3 bacterial `blastx` hits, all on the mitochondrion at 37.7–44.6% identity, consistent with alphaproteobacterial mtDNA ancestry. The mitochondrion CM118047.1 is excluded from nuclear TRG space as a matter of course, not as contamination.

#### 4.2 Tachinidae host-sequence screen

All **32** Tachinidae panel assemblies (**21.70 Gb**) were screened for host-insect sequence, since reared endoparasitoid assemblies can co-assemble host DNA. The procedure is scaffold-resolved and annotation-free: six-frame translation split at stop codons retaining ORFs **≥ 100 aa** (`seqkit translate -f 6 -s -m 100`); **random** subsampling to **≤ 250 ORFs per scaffold** at fixed seed **20260814** (first-*N* selection would bias to frame 1 and the scaffold 5′ end); best-hit assignment by `diamond blastp --sensitive -e 1e-8 --id 35 --query-cover 40 --max-target-seqs 1` against a taxonomically tagged panel of **1,372,035 proteins from 65 sources** with `group|species|accession` headers (Diptera_other 462,567/18 genomes; Vertebrate 278,253/3; Hymenoptera 123,893/5; Coleoptera 112,147/5; Diptera_Oestroidea 80,083/4; Hemiptera 78,665/3; Lepidoptera 73,856/3; Microbial 60,648/19; Orthoptera 37,988/1; Chelicerata 34,235/1; Neuroptera 17,649/1; Fungal 12,051/2).

Flags were deliberately split into two classes. **Foreign evidence** (drives verdicts): `foreign_eukaryote` = ≥ 8 informative hits, dipteran fraction < 0.50, ≥ 5 **distinct** non-dipteran subject proteins and no single subject holding ≥ 50% of the foreign hits; `microbial` = ≥ 5 informative hits, microbial+fungal fraction ≥ 0.30, ≥ 3 distinct microbial subjects. **Advisory** (reported, never decisive): `gc_outlier` = GC ≥ 8 points from the assembly median AND robust z >

4 AND length < 5 Mb; dark_short = < 100 kb with zero informative hits and ≥ 3 ORFs tested; repeat_array = ≥ 10 hits concentrated on fewer than one-fifth as many distinct subjects. Advisory scaffolds are **not** subtracted from the absence search, because the controls carry them too (the focal genome has 57 advisory scaffolds, 3.1 Mb) and subtracting them would manufacture false absences. Two rules were revised by the data and are part of the method: subject diversity is required for a foreign call (a *Cylindromyia interrupta* scaffold with 21 hits to a single ladybird protein at 100% identity over 104 aa is a mobile-element array, not contamination), and foreign subjects are counted across **all** non-dipteran groups rather than the dominant one, because a host lineage absent from the panel scatters its hits across whatever relatives are present.

Verdict thresholds could not be a multiple of the control baseline because that baseline is exactly zero, so absolute floors were used: minor_contamination at ≥ 0.10% of bp **or** ≥ 0.50% of scaffolds carrying foreign evidence, substantial at ≥ 1.00% of bp.

Two controls make the result interpretable. A **false-positive baseline** of 5 non-parasitoid genomes run through the identical procedure (*Calliphora loewi*, *C. vomitoria*, *Protophormia terraenovae*, *Sarcophaga caerulescens* — all Darwin Tree of Life assemblies from the same program and pipeline as the tachinids — plus the focal *C. hominivorax*) gave **0 foreign scaffolds and 0.0000% of bp across 466 scaffolds**. A **sensitivity control** used a chimeric genome of the focal assembly plus six *Danaus plexippus* chunks (4.25 Mb: 3 × 1 Mb, 2 × 500 kb, 1 × 250 kb), screened twice: against the full panel **6/6 spikes detected, 0/83 false positives** on genuine focal chromosomes; with all **73,856** lepidopteran proteins deleted from the panel — simulating a host lineage absent from the reference — **5/6 detected, 0/83 false positives**, the single miss being the 250 kb spike at exactly the 0.50 dipteran-fraction threshold. The implied **detection floor is ~250–500 kb** for an unrepresented host lineage.

Outcome: **30 clean, 2 minor_contamination, 0 substantial; zero scaffolds of host-insect origin in any of the 32**, so all 32 are usable both for absence calls and as the parasitoid arm of the specificity panel. Total foreign sequence across 21.70 Gb was **6 scaffolds / 385,008 bp = 0.0018%** spanning 5 species and 3 types (4 *Wolbachia* endosymbiont scaffolds in *Gymnosoma rotundatum*, *Lypha dubia* and *Tachina grossa* ×2; 1 chimeric dipteran + *Wolbachia* scaffold in *Tachina lurida*, 52.5% dipteran with 40 distinct dipteran subjects alongside 36.6% *Wolbachia*; 1 polyphyletic mobile-element scatter in *Phasia obesa*). All six were subtracted from both the prefilter loci and the Stage-B hit tables as a conservative measure; **zero hits** at ranks 9–8 fell on them. Genome-wide dipteran ORF-hit fractions overlap between tachinids (0.7853–0.9481, median 0.8510) and controls (0.8421–0.9257, median 0.8896), and no tachinid scaffold was assigned to a vertebrate. The screen tests coding signal only, resolves “dipteran or not” rather than species-level attribution, and cannot see a contaminant contig with no ORFs ≥ 100 aa.

#### 4.3 BUSCO

Assembly completeness was assessed with **BUSCO 6.1.0** in genome mode (miniprot-based) against **diptera_odb12** (release 2026-06-16, n = 5,067 markers from 76 genomes), run offline as busco -i <genome> -o <out> -m genome -l <lineage> --offline -c 32 -f (Simão *et al.* 2015). Results: focal GCA_051144965.1 **C = 99.4%** (S 99.1, D 0.3, F 0.1, M 0.6; 5,020 single-copy Complete markers); hap2 GCA_051144935.1 C = 99.4% (D 0.4); NCSU GCA_004302925.2 C = 99.4% but **D = 4.8%** (243 duplicated, 16× the USDA haplotypes) — an uncollapsed-haplotype signature, so this assembly supports **presence** only and no copy-number inference was drawn from it; sister

GCA_052576185.1 **C = 99.6%** (M 0.3); sister alternate GCA_052576165.1 C = 95.3% with **M = 4.7%** (237 missing markers), which is why it was never used alone for a sister absence call.

---

#### Absence-search calibration — full protocol

*(Supports §7.)*

#### 7A.1 Control construction

**Positive controls.** Four hundred genes were sampled at random without replacement (random.Random(20260809).sample) from the **5,020** BUSCO diptera_odb12 markers scored Complete and single-copy in the focal assembly (of 5,067 markers: 5,020 Complete, 32 Duplicated, 4 Fragmented, 28 Missing). All 5,020 had an extracted protein, so the sampling frame suffered no attrition. Queries were the protein sequences BUSCO itself extracted from the focal genome (single_copy_busco_sequences/*.faa), **mean length 641 aa**. These genes are single-copy and universal across Diptera, so a panel genome that fails to return one has failed for a search-power reason, not a biological one.

**Negative controls.** Two hundred of those same proteins had their residues randomly permuted (random.Random(20260810).shuffle), preserving length and amino-acid composition exactly while destroying homology; any hit is a false presence. Because a shuffled *query* tests only one side, two further nulls were added: the focal genome mononucleotide-shuffled within each scaffold (N positions preserved) searched with the 400 real queries, and the 400 BUSCO profile HMMs searched against ORFs of that shuffled genome.

#### 7A.2 Searches and coverage

The pairwise route ran **tblastn (BLAST+ 2.15.0)** protein-versus-translated-genome with -evalue 1e-2 -max_target_seqs 5 on **unmasked** genomes and **default filtering** — i.e. the pair (-seg 12 2.2 2.5, -comp_based_stats 2). This is a material detail: the calibration therefore measures search power under the default filter and, as it used proteins of ordinary composition, could not have exposed the artifact of §6. The confirmatory profile route ran hmmsearch (HMMER 3.4) with the 400 BUSCO curated HMMs against six-frame stop-to-stop ORFs ≥ 40 aa (seqkit translate -f 6 -s -m 40); ORF splitting is mandatory because hmmsearch aborts fatally on any target sequence above 100 kb, so a chromosome-scale scaffold cannot be fed to it directly. Thresholds were **not** fixed at run time: the best-hit E-value per query per genome was recorded and the sweep (1e-3, 1e-5, 1e-10, 1e-20, 1e-30, 1e-50, 1e-100) computed afterwards, so every threshold is scored on identical alignments.

Coverage: tblastn on **68 of 70** target genomes (the 67-assembly panel plus the hap2 and NCSU *C. hominivorax* assemblies; GCA_982551545.1 *Ramonda spathulata* and GCA_052576165.1 *C. macellaria* alternate were still executing and their rates are **unmeasured and must not be assumed**). The profile route covered **20** genomes, chosen before any results were seen to span the quality range.

#### 7A.3 Operating threshold and the two rates

Recovery is saturated and flat across the chosen window: median recovery 1.0000 at 1e-3, 1e-5 and 1e-10, with mean false absence 0.00243, **0.00246** and 0.00254 respectively, and 4 of 68 genomes below 99% recovery at each. Across all 68 genomes the 200 shuffled proteins produced **0 hits at E ≤ 1e-5 in 13,600 independent opportunities** and **1 hit at E ≤ 1e-3** (*Nowickia ferox* GCA_936439885.1); the genome-scale nulls agree (no tblastn hit at any swept threshold against the mononucleotide-shuffled focal genome; 0 of 400 profiles hit its ORFs at E ≤ 1e-3). The strongest null hit anywhere was **$E = 6.2 \times 10^{-3}$**. As a power control in the other direction, the 400 profiles recovered 400/400 of their own source proteins at E ≤ 1e-5.

**The operating threshold was therefore fixed at $E \leq 1 \times 10^{-5}$**: the most permissive threshold with a zero false-presence rate across the panel, ~2.7 orders of magnitude below the empirical null ceiling, and sitting in a flat region of the recovery curve. For an absence call a permissive threshold is the conservative direction, since it makes absence harder to declare; 1e-3 would be marginally more conservative still but admits a demonstrated false presence, and in a TRG pipeline a false presence in an outgroup silently kills a real candidate — the worse error.

**False absence** is computed per genome as 1 − (positive controls recovered at threshold / 400) and summarised across genomes: at E ≤ 1e-5 the **mean is 0.246% (median 0.000%, worst 2.75%), exactly zero in 37 of 68 genomes**. **False presence** is computed per genome as (shuffled negatives returning any hit at threshold / 200) and is 0/200 in all 68 genomes. Treating genomes as independent, the joint probability of calling a family restricted purely through search failure is ≈ 0.0025^k for k outgroup genomes, negligible beyond k = 2 — with the caveat, measured in the same data, that failures are not fully independent: 31 of 68 genomes missed at least one control, only 2 markers were missed in ≥ 3 genomes, and one marker (62727at7147) accounts for 12 of the 67 total misses.

Per-genome evidence bars were assigned from recovery: **standard** (63 genomes, recovery ≥ 99.5%), **standard_note** (1 genome, 99.0–99.5%: *Sarcophaga peregrina* GCA_014635995.1 at 99.00%), and **raised_requires_second_method** (4 genomes, recovery < 99%, where an absence call must be confirmed by the profile route before counting toward the restriction node): GCA_963576795.1 *Metopia argyrocephala* 97.25% (11/400 missed), GCA_982382495.1 *Nyctia halterata* 98.00% (8/400), GCF_015586225.1 *Lucilia sericata* 98.25% (7/400) and GCA_914767995.1 *Thecocarcelia acutangulata* 98.75% (5/400). Only *L. sericata* can affect a restriction call, being a rank-7 Calliphorid. The margin over noise is wide in general (median control $-\log_{10}E$ between 132 and 180, median 145) but is governed by the *hardest* control in each genome, whose distribution runs from 3.7 (worst genome) through 11.2, 16.7, 19.5 to 21.5 (best); in *M. argyrocephala* the hardest recovered control sits at **$E = 2.0 \times 10^{-4}$**, only ~1.5 orders above the null ceiling, which is the concrete reason its bar is raised.

Assembly quality does not quantitatively drive apparent absence at the operating threshold: contig N50 versus recovery gives Spearman **$\rho = +0.28$, $p = 0.021$, $n = 68$**, assembly span $\rho = -0.04$ ($p = 0.77$) and scaffold count $\rho = -0.21$ ($p = 0.090$). As the threshold tightens the N50 correlation *weakens* ($\rho = +0.18$ at 1e-30, +0.15 at 1e-50, both n.s.) while phylogenetic rank strengthens sharply (**$\rho = +0.57$, $p = 3.8 \times 10^{-7}$ at 1e-50**) — strict thresholds measure evolutionary distance, not assembly quality. The measurements that fixed the engine choice (tblastn versus profile-HMM) and that proved soft-masking sensitivity-neutral are in §7B.

#### 7A.4 Length-stratified detectability

Because the BUSCO controls are conserved, single-copy and long (mean 641 aa), the 0.246% figure is an **upper bound on search power** for conserved genes and bounds nothing for TRG candidates themselves; no BUSCO-based calibration can. A length- and rate-stratified detectability measurement was therefore made directly on the focal-to-sister comparison. A seeded random sample (seed 20260814) of the focal proteome was searched with tblastn against the unannotated *C. macellaria* genome GCA_052576185.1 using **-evalue 1 -seg yes -max_target_seqs 1** — note that this measurement deliberately uses -seg yes (with -comp_based_stats at its default of 2), because the sister carries proportionally more repeat sequence and the purpose here is the behavior of a conventional absence call, not maximum sensitivity. **2,000 of 3,000 drawn proteins completed** (8 of 12 whole random chunks; the remaining 4 were still running against the 555 Mb subject and are excluded — the completed chunks are whole random chunks of a random sample, so the estimate is unbiased, and the binomial 95% CI on 99.55% at $n = 2,000$ is ±0.3%).

Detectability at $E \leq$ 1e-5 is **99.55% overall (1,991/2,000)**, 99.70% at $E \leq$ 1e-3, with median best E-value $2.95 \times 10^{-150}$ and 91.9% of detected proteins better than 1e-50. Stratified: **>600 aa 100.00%** ($n = 671$), 300–600 aa 99.85% (686), 150–300 aa 99.54% (432), **<150 aa 97.52%** (202) — i.e. a **2.48% false-absence rate** for the length class occupied by four of the five candidates. By rate class: $\omega < 0.05$ 99.74% (782), 0.05–0.15 99.52% (829), 0.15–0.4 99.72% (356), $\omega > 0.4$ 95.83% (24). **Length, not evolutionary rate, is the binding constraint** at this divergence: detectability is flat across a tenfold range of $\omega$ but falls monotonically with decreasing length. Of the 9 undetected proteins, 7 are < 160 aa and 5 of those produced a hit at 91–100% identity that failed $E \leq$ 1e-5 on length alone (best E 1e-4 to 0.16). **We therefore use 2.48%, not 0.246%, wherever an individual candidate’s absence is at stake**, and we note that it too is measured on the conserved proteome and is an upper bound on detectability for a genuinely fast-evolving restricted gene; each candidate row carries a short_orf_error_band label recording which side of 150 aa it falls on (29 of 54 candidates < 150 aa).

---

#### Engine choice and soft-masking invariance

*(Supports §7; these two measurements fixed the absence engine and retired the masked-genome caveat, and neither is required to read any Results claim.)*

On the 19 genomes with both methods, tblastn and the profile route are **indistinguishable at the operating threshold** (both medians 1.0000; worst genome 97.25% vs 97.75%) and tblastn is the more sensitive of the two under far stricter thresholds (medians 0.9450 vs 0.8475 at 1e-50 and 0.7325 vs 0.5250 at 1e-100, Wilcoxon $p = 1.3 \times 10^{-4}$), because the BUSCO profiles score against a 76-genome dipteran consensus whereas tblastn compares directly with the focal protein. tblastn at $E \leq$ 1e-5 was therefore adopted as the primary absence engine and the profile route demoted to the confirmatory second method for the four raised-bar genomes.

Soft-masking was **proven**, not assumed, sensitivity-neutral: the focal genome was converted to **100% lowercase** — a maximal soft-mask far beyond the 29–41% a real library masks, bit-identical in sequence — and the identical search re-run. **All 400 positive controls returned an**

**exactly identical best-hit E-value**, recovery was unchanged at every swept threshold, false presence remained 0/200, and there were **zero discordant presence/absence calls**. This result applies to soft-masking under default filtering only; the report records explicitly that it does not transfer to -seg yes, -dust, -db_soft_mask or hard-masking, and that the profile/ORF route on masked genomes remains untested. The sister-genome lowercase arm was queued but did not finish. —

#### Divergence dating of crown *Cochliomyia*

**Orthology projection.** The sister genome is unannotated, so rather than use BUSCO markers — which are protein-only in BUSCO’s output (so dS is not computable without re-deriving codons) and are in any case the most conserved gene class, the wrong reference for a TRG project — the **entire focal proteome** was projected onto every comparison genome with **miniprot 0.18-r281** (--gff --aln --outn=1 --outs=0.8). One longest-isoform protein per locus was taken by collapsing on GFF locus_tag: **12,104 query proteins** from the 12,429 protein-coding loci (410 dropped as < 100 codons, 6 for CDS/protein length or internal-stop inconsistency). Because every genome is projected through the same focal protein frame, all pairwise comparisons share one codon coordinate system and no MAFFT step is needed; all **45 pairwise comparisons** among the 9 projected taxa were computed (~500,000 gene-pair estimates), which supplies the replicate calibrations and congeneric controls for free. miniprot recovered **12,062 of 12,104** focal proteins (99.65%) in the sister genome, and **12,062 1:1 orthologs** form the dating set.

**Codon extraction and its validation.** miniprot’s --aln block (##ATN nucleotides, ##ATA translated target, ##AQA query protein) was parsed to emit a per-gene map from focal residue index to aligned target codon, stripping introns (lowercase runs) and ~N~ gap markers and skipping deletions, in-frame stops, ambiguous codons and frameshift columns. The parser was validated against ground truth rather than exit status: the consumed ##AQA residue matched the actual focal protein residue at the assigned index in **0 mismatches across 202,558 residue columns in 300 blocks**, and the parser’s final residue index equalled miniprot’s own reported query end in **300/300** blocks (an earlier version scored 2,393 mismatches because frameshift columns carry a space in ##AQA and must not advance the residue counter). Translating each extracted target codon and comparing it with miniprot’s own translation gave **0 mismatches in 4,206 codons**.

**Divergence estimation.** Per gene and per pair, **PAML 4.10.10 yn00** (Yang & Nielsen maximum- likelihood counting; icode=0, weighting=0, commonf3x4=0) was used. yn00 applies **complete deletion** across all sequences in a dataset — verified directly: adding one 50%-gap third sequence moved a pair’s estimate from dS = 0.196 (S = 231.3 synonymous sites) to dS = 0.168 (S = 166.5), a 14% shift in dS and a 28% loss of sites purely from an unrelated taxon. Every pair was therefore computed in its own file from the intersection of that pair’s clean codons, batched with ndata to avoid per-gene container startup.

**Why dN and not dS.** dS is saturated at **every** dated node: medians 1.406–3.234 with **71.8–96.1% of genes above dS = 1**, and the ordering is violated (*Calliphora vicina* at 37.9 Mya has a *lower* median dS, 1.406, than *Chrysomya bezziana* at 31.8 Mya, 1.529). The crown-*Cochliomyia* estimate also moves systematically with the saturation filter, climbing monotonically from 5.6 Mya with no cap (11,833 genes) through 6.0 (dS < 2.0), 7.6 (dS < 1.0) to 8.8 Mya (dS < 0.5, 830 genes) and **converging on the uncapped dN estimate of 8.7 Mya** (11,126 genes) — so a dS number taken at face value would have read ~5.6 Mya, roughly 35% too young. dN is unsaturated (medians 0.018–0.163) and clock-like, its implied per-Myr rate varying by only ±12% across nodes spanning 31.8–62.6 Mya (rN = 0.00186–0.00261 $Myr^{-1}$). **dN is the point estimator; unsaturated dS is a concordance check.**

**Calibration.** The estimator is a **path-length ratio**, which is internal and cancels the pipeline: for a dated outgroup O of age *T*, t(crown *Cochliomyia*) = [d(hominivorax, macellaria) / d(hominivorax, O)] × *T*, with both distances root-to-tip sums over the same gene set. Calibration ages come from Beza-Beza *et al.* 2026 (31.8 / 37.9 / 45.0 / 62.6 Mya). The *Lucilia cuprina*/*L. sericata* pair was **rejected** as the anchor despite being the obvious choice: no published node age exists for it and the pair has documented hybridisation. Per-outgroup dN estimates (2,000-replicate gene bootstrap CIs, which reflect **sampling error only**) are *Chrysomya bezziana* 8.73 (8.59–8.88), *C. rufifacies* 8.46 (8.32–8.60), *Lucilia cuprina* 9.06 (8.90–9.20), *L. sericata* 9.21 (9.04–9.38), *Calliphora vicina* 9.54 (9.39–9.70), *Sarcophaga bullata* 7.34 (7.19–7.47) and *Musca domestica* 6.52 (6.40–6.63). The **point estimate, 8.6 Mya, is the mean of the two nearest Chrysomyinae-calibrated dN estimates** — the least-saturated dated node and the one bracketing the focal clade.

**Checks.** A relative-rate test gives hominivorax/macellaria distance ratios of 1.013–1.053 for dN and 1.031–1.090 for dS across five outgroups, i.e. the focal lineage is 1–5% faster, propagating to well under 0.5 Myr on an 8.6 Myr estimate. Regression-to-the-mean was tested by choosing the unsaturated gene set from an *independent* third taxon: within Calliphoridae the estimate is unchanged (7.6–8.2 Mya on both dN and dS across the five selection taxa); the two deep selection taxa perturb it (dS 9.11 for *Sarcophaga*; dS 10.09 and dN 13.34 for *Musca*) but retain only 121–531 genes against ~1,200–1,750 and select the slowest-evolving tail, the expected direction of bias from a shrinking, rate-biased gene set. Congeneric control pairs confirm the pipeline resolves this timescale: *L. cuprina*/*L. sericata* dS = 0.236 and *C. bezziana*/*C. rufifacies* dS = 0.766 bracket *Cochliomyia* at dS = 0.269, all three unsaturated; neither control pair was used as a calibration.

**Uncertainty.** Gene sampling contributes ±0.15 Mya and is negligible. The calibration CI (28.3–35.2 Mya) propagates multiplicatively to **7.7–9.5 Mya**; the choice of Calliphoridae calibration node gives 8.5–9.5; the estimator choice (dN vs unsaturated dS) runs 15–20% younger on dS; and admitting the deep dN-saturating nodes pulls the lower bound to 6.5. **We report ~8.6 Mya, interval 7.7–9.5 Mya and conservatively 6.5–9.5 Mya, dominated by calibration rather than sampling uncertainty**, and quote the point estimate as ~8.6 and never 8.60. It passes the literature upper bound with wide margin (crown Chrysomyinae 31.8 Mya, CI floor 28.3), crown *Cochliomyia* being ~27% the age of crown Chrysomyinae. Summary statistics for the dating set: median dS 0.2687 (IQR 0.1917–0.3629; 5th–95th percentile 0.1051–0.5609; only 1.33% of genes above dS = 1), median dN 0.0184, median ω 0.0699, median 437 aligned codons. At this divergence the median amino-acid identity is 98.2% (Poisson-corrected from dN) while synonymous sites are ~76% identical, which is why **protein- level search is the correct instrument for the sister comparison and nucleotide search is not**. We note that the deposited outgroup_ladder.tsv retains the pre-dating state (div_mya blank, div_range “<31.8 (upper bound only)”) while species_catalog.tsv carries the 8.6 Mya estimate; filling the ladder would change staging inputs and was left to a deliberate decision.

---

#### Computational environment and containers

All analyses ran inside Singularity/Apptainer images on a shared 256-core x86_64 host with 1 TB RAM, except AlphaFold 3, which ran on a separate aarch64 GPU host. User namespaces were disabled on the compute host, so images were **pulled** from the Galaxy depot rather than built. The per-tool manifest records package, version, conda build string, image path, source URL and verification status for 24 tools: **BLAST 2.15.0** build pl5321h6f7f691_1 (tblastn, makeblastdb, and the blastp runs, in anopheles-trg_1.0.0.sif); **DIAMOND 2.1.9** build h43eeafb_0; **MMseqs2 17.b804f** build hd6d6fdc_1; **HMMER 3.4** build hb6cb901_4 (hmmbuild, hmmsearch, phmmer); **miniprot 0.18** build h577a1d6_0 (self-report 0.18-r281); **MAFFT 7.525** build h031d066_1; **trimAl 1.5.1**; **IQ-TREE 3.1.2** (binary iqtree3); **HyPhy 2.5.99**; **RepeatModeler 2.0.9** build pl5321hdfd78af_0; **RepeatMasker 4.2.4** (same image, bundling rmblast 2.17.0); **HISAT2 2.2.2**; **STAR 2.7.11b**; **StringTie 3.0.3**; **SAMtools 1.24** build h9dcdb79_1 (bundling HTSlib 1.24); **SeqKit 2.13.0** build he881be0_0; **sra-tools 3.4.1** build 2_linux_64 (prefetch, fasterq-dump); **BUSCO 6.1.0** build pyhdfd78af_1; **Foldseek 9.427df8a**; **bedtools 2.31.1** build hf5e1c6e_2; **TRF 4.10.0rc2**. Nineteen of the 24 tools were reused from verified prior project images and five were newly pulled. Two version records disagree between files and are flagged rather than resolved: rmblast (2.17.0 in the container manifest, 2.17.1+ in the RepeatModeler run-state card) and SeqKit (2.13.0 in the container manifest, 2.8.2 in the calibration report).

**The container manifest carries no image digest column; its only hashes are conda build strings, which identify a package build but not the image contents. The SHA256 digests of the images as executed are therefore recorded here: anopheles-trg_1.0.0.sif 76b4e41837078777234e90f2f0f7a1c6df4c5854e5839b172875fd0c9deb07e7; anopheles-trg-selection_1.0.0.sif f3bc2d1a60bd083de46746bcc471b7780bfa75cb26606a3be037fceadabad43d; anopheles-trg-foldseek_1.0.0.sif da52ff7034757155b0aaec2e1e054545c5c615ac35a088d9eef49159082d4c89; spe.sif 50bbd92dfa18188491f96de27e9ab33d433ddf4c23d6bf82fa1d4376f56164fd. Analyses also recorded one de novo library checksum (Chom-families.unclassified.fa, 677 sequences, MD5 prefix 6e01e751…). minimap2, used for every read alignment in axes 2 and 5, is** absent from the container manifest entirely; it was run as minimap2 2.28-r1209 from anopheles-trg_1.0.0.sif.

Host-sharing constraints were explicit and are reported because they shaped the design: all project work ran at nice -n 19 with ionice -c3 applied to the singularity exec invocation so children inherit it, under a project ceiling of $\leq 32$ cores during discovery and $\leq 48$ across three concurrent tracks, with load-gated queues that pause while the 1-minute load average exceeds a configured limit. This is why full-panel masking was replaced by a subsampled estimate (§3.3) and why discovery used a cascade (§5.3).

---

---

### Protocol detail moved from the main Materials and Methods

#### Focal, sister and replicate assemblies

The focal genome is **GCA_051144965.1** (Cochliomyia_hominivorax_M2_hap1_scaffolds, USDA-ARS, isolate Jam-Pan-F1, whole body, Panama: Pacora, released 2025-06-30; PacBio CCS, HiFiASM v. 0.24.0-r702; 82 scaffolds / 139 contigs, scaffold N50 85,577,150 bp, contig N50 17,497,352 bp, 455,542,081 bp excluding the mitochondrion and 455,558,104 bp including it, GC 27.5%; BioProject PRJNA1237801, BioSample SAMN48703011). Its annotation (GCA_051144965.1-GB_2025_07_08, NCBI EGAPx, released 2025-07-08) contains **13,369 genes in total, of which 12,429 are protein-coding** and are represented by **23,768 protein records** (Tandonnet *et al.* 2023; Hickner *et al.* 2026).

Comparison assemblies of the same species were the second pseudohaplotype **GCA_051144935.1** (same isolate and BioSample; 464,948,378 bp) and the independent North Carolina State University assembly **GCA_004302925.2** (534,384,686 bp, scaffold N50 101,522,387 bp, contig N50 418,925 bp). The sister species *Cochliomyia macellaria* is represented by **GCA_052576185.1** (554,627,798 bp nuclear, 554,643,853 bp with organelle) and its alternate haplotype **GCA_052576165.1** (494,887,609 bp). Submitter, isolate, locality, sequencing technology and assembler for each are in Supplementary Methods.

Staging, MD5 integrity verification and the dated-ladder construction are in Supplementary Methods.

The discovery ladder has **ten ranks**, oldest to youngest: Vertebrata (1), Insecta_other (2), Diptera_basal (3), Schizophora (4), Calyptratae (5), Oestroidea (6), Calliphoridae (7), Chrysomyinae (8), Cochliomyia_genus (9), focal tip (10). The **restriction node is Cochliomyia_genus (rank 9)**: a gene is a candidate if no significant homolog is detected at rank $\leq 8$. The machine-readable catalog (species_catalog.tsv, 128 rows) carries per-accession token, tag, species, clade, rank, div_mya, representative flag and synteny columns, plus provenance columns.

---

#### Staging of focal proteins

The parent pipeline’s stage_multi.py could not parse this assembly’s protein FASTA headers, so a replacement (stage_focal.py) took the gene↔protein mapping from the NCBI GFF3 (locus_tag on gene features, protein_id on CDS) and kept the **longest protein per gene**, rewriting the header to the bare gene ID. **23,768 protein records reduced to 12,429 genes with 0 unmapped**, and proteome↔GFF3 identifiers matched **12,429/12,429** — the precondition for the synteny stage. Input files are selected explicitly; the script hard-refuses a cds_from_genomic input by filename and rejects a nucleotide FASTA by composition. The 12,429 figure is the protein-coding subset of the 13,369 annotated genes (13,311 gene features plus pseudogenes) and is the correct input to a protein-homology search.

#### Ladder construction and the hard gate

stage_multi.py retains a clade as a stratum only if it has ≥ 1 proteome and drops proteome-less clades **silently**. Ranks 9 and 8 have **zero** proteomes on disk, and those two clades *are* the restriction boundary, so an unmodified run would have jumped focal → Calliphoridae and emitted confident “Calliphoridae-restricted” calls with the genus test never performed. Ladder construction was therefore replaced by build_ladder.py, which builds strata from the hit tables that exist and **exits non-zero unless both Cochliomyia_genus and Chrysomyinae are present with non-empty tables**. The gate passed: 9 strata, rank 9 with 12,323 genes carrying a hit and rank 8 with 12,291. The pipeline’s own assign_phylostrata.py, hdf_correction.py, select_candidates.py and classify_synteny.py ran unedited (Athrey *et al.* 2026).

#### Axis 2 — transcript support (mandatory) — read processing

**Processing.** Per run: prefetch / fasterq-dump --split-3 -e 4 (sra-tools 3.4.1); subsampling to **6,000,000 reads per mate file** by head (equal line counts from each mate keep pairs in sync; 6 M reads is ample to detect locus expression); splice-aware alignment with minimap2 -ax splice -t 4 --secondary=no to the focal reference; coordinate sort and index with samtools; mapped-read count by samtools view -c -F 4, with a hard guard that refuses to write a coverage row if the mapped count is zero or empty. hisat2 was not available in any container on the host, which is why minimap2 was used; this is recorded so a reader does not assume hisat2 from the manifest. Per-locus counts and breadth were computed with bedtools multicov -split -bams <bam> -bed <candidate loci> and bedtools coverage -split -a <loci> -b <bam> (bedtools 2.31.1). Breadth of coverage is invalid for the first four runs processed, where bedtools was run without -split; -split was added for the remainder and the axis-2 decision rests on **counts**, which are unaffected.

#### Axis 2 — transcript support (mandatory) — germline run

**Germline run.** *C. hominivorax* has exactly one testis library and no ovary library, and *C. macellaria* no dissected germline at all, so germline coverage was registered in advance as a known power limit. The single run **SRR3681113 (PRJNA324578, Illumina Genome Analyzer IIx, paired, 54 bp reads)** first returned zero mapped reads because of a **parameter error**: 54 bp reads are too short for minimap2 -ax splice, which targets long and spliced reads. Re-running the identical FASTQ files with **minimap2 -ax sr -t 4 --secondary=no** mapped **10,286,491 reads (~86%)**, confirmed by a 1,000-read control (splice mode 0 mapped, sr mode 826 mapped); the script was also rewritten to align and sort in separate steps with explicit return-code checks and samtools quickcheck, and two earlier diagnoses of the failure are retracted in the deposited audit. An audit of the other 18 libraries found 3.4–11.8 M mapped reads each, so none had silently failed this way; the testis library was the only 54 bp dataset. Testis support is reported as **read counts per gene**, not as tissue specificity, because it rests on a single unreplicated run: ACRADG_000755 255 reads (739.1 reads/kb CDS), ACRADG_008714 80 (220.4), ACRADG_006543 20 (47.6), ACRADG_007984 4 (4.6), ACRADG_006637 0. All three excluded or refuted genes have exactly 0 testis reads, so no axis-2 verdict changes.

#### Axis 5 — wild-population presence — read processing

**Processing.** prefetch --max-size 60G then fasterq-dump --split-3 -e 4; subsampling to **12,000,000 reads per mate file** (~4× genome coverage, ample for presence/absence and for variant calls at five loci); alignment with **minimap2 -ax sr -t 4 --secondary=no** — the short-read mode, not splice, because the data are genomic — piped to samtools sort, then samtools index; mapped-read count by samtools view -c -F 4 with the same zero-mapped guard. Mapped counts were consistent across the eight runs at **20.9–24.0 M**.

#### Axis 5 — wild-population presence — breadth computation

**Breadth computation.** Per-base depth over the five candidate loci was obtained with samtools depth -a -b <loci.bed> and bedtools coverage -a <loci.bed> -b <bam> -mean, and breadth was computed in a deposited Python step as the fraction of bases in the locus interval with depth ≥ 1 (breadth_1x) and ≥ 5 (breadth_5x), taking missing positions as depth 0 over the half-open interval (start+1 … end). Mean depth is the arithmetic mean over the same positions.

#### Structure prediction — MSA depth extraction

**MSA depth** was taken as the number of sequences in each gene’s AF3 _data.json, and the file size recorded alongside it: 1 (ACRADG_007984, 1,238 B), 1 (ACRADG_000755, 719 B), 3 (ACRADG_008714, 1,107 B), 4 (ACRADG_006543, 1,401 B) and 5 (ACRADG_006637, 1,316 B) — **median 3, range 1–5**, with two targets effectively single-sequence. **pTM and fraction_disordered were read directly from each gene’s top-ranked *_summary_confidences.json**, and per-sample ranking_score from *_ranking_scores.csv. Results: pTM 0.21 / 0.13 / 0.32 / 0.20 / 0.21 and fraction_disordered 0.73 / 1.00 / 0.71 / 0.37 / 1.00 for ACRADG_000755 / 006543 / 006637 / 007984 / 008714; has_clash = 0.0 and iptm = null (monomers) throughout; top-model ranking_score 0.57 / 0.63 / 0.67 / 0.39 / 0.71 (per-sample ranges 0.4530–0.5709, 0.6260–0.6299, 0.5332–0.6725, 0.2272–0.3872, 0.5252–0.7069). Mean pLDDT and the fraction of residues below 50 or at/above 70 were computed from the per-residue pLDDT in the same outputs: mean pLDDT 42.1 / 50.3 / 59.5 / 35.3 / 39.2, with 84% / 51% / 11% / 85% / 88% below 50 and 0% / 0% / 2% / 0% / 0% at or above 70 — **no candidate exceeds 2% of residues above pLDDT 70**.

#### Structure prediction — ribosomal controls

**Ribosomal-protein controls.** Because a uniformly negative MSA result is indistinguishable from a search that silently did nothing, two conserved proteins from the **same focal proteome** — KAM7362883.1 (RpL24-like, 191 aa) and KAM7363044.1 (RpL13A, 205 aa) — were pushed through the identical container, database mount and thread budget. They returned **5,739** and **8,208** homologs with 4.47 MB and 4.96 MB _data.json files, a ~2,300-fold separation from the candidates’ 1–5. The controls establish that the search machinery finds deep alignments when they exist; they do **not** establish sensitivity in the sparse regime, since two maximally conserved proteins guarantee a large gap by construction. Structure prediction was pre-registered as uninformative for this gene class and is reported as a property of the input rather than a finding about the proteins (Jumper *et al.* 2021; Ruff & Pappu 2021; Akdel *et al.* 2022; Wilson *et al.* 2022). The models are deposited as a resource and no structural inference is drawn.

#### Cross-species expression in *C. macellaria*

**Data source.** The transcriptome is a *de novo* assembly of 93 *C. macellaria* RNA-seq libraries generated at Texas A&M University and described by Sze *et al.* (2017), where it served as the demonstration data set for the kCombine assembler. The set comprises 84 wild-type libraries (PRJNA494545, BioSample SAMN10171544, isolate College Station, collected 2013) covering three biological replicates of each combination of seven developmental stages and four temperature regimes, and nine libraries from development-time selection lines (PRJNA494544, BioSample SAMN10171543, isolate Longview 2). Stage abbreviations are F3I, feeding third instar; EPF, early post-feeding third instar; LPF, late post-feeding third instar; EP, early pupa; MP1 and MP2, mid-pupal points approximately one third and two thirds through development; LP, late pupa. Temperature labels are T20, T25 and T30 for constant rearing at 20, 25 and 30 °C, and Flux for a regime fluctuating between 20 and 30 °C with a mean of 25 °C, on a 14:10 light:dark cycle at 50% relative humidity. Each RNA sample was pooled from five individuals. Sequencing was paired-end on an Illumina HiSeq 2000. The read length is given as 100 bp in that project's final report, whereas the SRA metadata imply 2 × 125 bp. We could not resolve the discrepancy from the deposited records, and it does not bear on any result reported here: the assembly is used qualitatively, to ask whether a transcript matching each candidate is present.

**Searches.** Each of the five candidates was searched against the assembly in three forms: the soft-masked genomic locus, the coding sequence, and the protein. Best E-values per candidate and query form are given in Table S13. The alignment programs, filtering parameters, E-value cutoffs and the total length of the searched database were not recorded with the results supplied to us, so these E-values cannot be placed on the same scale as the genome-based thresholds used elsewhere in this study and are not used in any restriction call. Query forms for which no value was supplied are recorded in Table S13 as ‘not reported’ rather than as absence of a hit.

**Note on the two *C. hominivorax*-specific candidates.** ACRADG_000755 returned a strong match to the full genomic gene span ($E = 2.13 \times 10^{-149}$) but no coding-sequence match, placing the similarity outside the coding sequence, in untranslated, intronic or repeat-derived sequence rather than in a homologous open reading frame; its protein-level match ($E = 1.59 \times 10^{-4}$) lies above our $1 \times 10^{-5}$ operating threshold. For ACRADG_006543, a protein-level match to the transcriptome ($E = 9.89 \times 10^{-7}$) was not recovered in either *C. macellaria* genome assembly, where the fully unmasked tblastn search returned a best E-value of 0.024, roughly four orders of magnitude weaker. Database size does not reconcile the two values: rescaling the transcriptome E-value to the 554 Mb genome search space would require the assembly to be smaller than approximately 55 Mb. We treat the genome assemblies as the authority on whether a locus is present, because a transcript attributed to *C. macellaria* must be transcribed from the *C. macellaria* genome, and the same unmasked search recovered the *C. macellaria* orthologs of the three genus-restricted candidates at 477, 130 and 78.6 bits, establishing that it detects orthologs at this divergence. We therefore do not treat the transcriptome match as evidence of an ortholog. Its origin cannot be established from the material available to us: a mis-assembled or chimeric contig, sequence from another species present in the pooled libraries, and chance similarity within a large transcript set are all consistent with what was supplied, and the search parameters noted above would be needed to distinguish them. The restriction calls reported in this study rest on the genome searches, in which no homolog was detected at the calibrated threshold.

#### Intrinsic disorder, disordered binding regions and linear motifs

**Predictors and versions.** AIUPred v3.1.3 was installed from the developers' repository and run as aiupred -i <fasta> -o <out.tsv> -b -l, where -b adds disordered binding-region scores and -l adds flexible-linker scores. metapredict v3.1.1 was run locally. flDPnn v1 was run on the web server at biomine2.cs.vcu.edu/servers/flDPnn/ and flDPnn3 at biomine.cs.vcu.edu/servers/flDPnn3/, both accessed in November 2026. Both are reported because they give different results; because flDPnn3 returns disorder only, all function-level predictions (protein-, DNA- and RNA-binding) derive from the v1 run. MoRFchibi SYSTEM release 1.0 was run at morf.msl.ubc.ca, one sequence per submission. DisoRDPbind was run on all five proteins. ESpritz values were taken from column 7 of the MoRFchibi output; this is a component score within that pipeline rather than raw ESpritz output, and published ESpritz thresholds are set per decision rather than at 0.5, so the column is read with caution. Short linear motifs were retrieved from ELM using *gget elm*. For predictors returning a propensity rather than a binary call (AIUPred, metapredict, the ESpritz column), residues scoring at or above 0.5 were treated as disordered; flDPnn v1 and flDPnn3 provide binary calls, which were used where available. For flDPnn v1 the binary call and the thresholded propensity disagree on ACRADG_006543 (100% versus 82% disordered); Table S9 tabulates the binary call. Flexible-linker scores were generated by the -l option but were not interpreted further.

**Homology dependence of the predictors.** AIUPred, metapredict and ESpritz operate on single sequences, whereas flDPnn requires a position-specific scoring matrix and therefore homologs. flDPnn v1 is the most conservative of the five and returned low disorder estimates for ACRADG_000755, ACRADG_006637 and ACRADG_008714. The absence of homologs for ACRADG_006543 was confirmed independently four times: flDPnn could not build a position-specific scoring matrix, the MoRFchibi ICS conservation term returned a flat default value, the DIAMOND search within *gget elm* returned no alignments against the ELM database, and the ELM ortholog table was empty. The MoRFchibi ICS column is constant at 0.26695 for ACRADG_006543, ACRADG_000755, ACRADG_006637 and ACRADG_007984, and takes eight distinct values between 0.207 and 0.267 for ACRADG_008714, which is therefore the only candidate with conservation signal available to that module. This constitutes a further independent line of absence evidence alongside the tblastn, blastp, AlphaFold3 MSA, profile-HMM and structural searches reported in the main text.

**Hydropathy control.** Kyte–Doolittle hydropathy was computed over sliding 12-residue windows, matching the width of the 79 to 90 region, giving 128 windows across the 139 residues of ACRADG_006543 (positions 1–12, 2–13, and so on to 128–139). The most hydrophobic window is 55–66 (LQNLAISMDPVV) at +0.94, which ranks first; the window at 79–90 scores −0.62 and ranks 37th. Correlation between per-residue hydropathy and MoRFchibi MC score is weak ($r = +0.235$ across all 139 residues; $r = +0.109$ across the 128 windows). The hydropathy values quoted in the main text and in Fig. 4B were recomputed from the deposited protein sequence.

**Relationship to the AlphaFold3 models.** Per-residue pLDDT values for all five candidates are reported under Structure prediction above. For ACRADG_006543 the segment means are 55.1 for residues 1–26, 49.8 for 77–90, 51.5 for 94–108 and 42.6 for 55–66, against a protein mean of 50.3, and no residue exceeds pLDDT 70. The model is therefore concordant with the whole-protein disorder call but does not independently single out residues 77–90, which score below the protein mean. Because MSA depth for these targets is 1 to 5 sequences, low pLDDT is in part an artifact of homology sparsity, and pLDDT is not treated here as an additional disorder predictor.

**Limitations.** Short motifs occur frequently by chance in sequences of this composition. ACRADG_006543 is 139 residues, fully disordered and rich in serine, threonine and proline, and the 52 motif hits retained after filtering are consistent with that composition; seven MOD_GSK3_1 and two MOD_CK1_1 hits in particular reflect serine and threonine density rather than specific signal. The predictors are also not fully independent: flDPnn and DisoRDPbind share training benchmarks and feature types, while MoRFchibi scores and ELM motif matches are both driven by local proline and tyrosine composition, so the hydropathy control excludes a bulk-hydrophobicity artifact but not a compositional one. The WW, SH2, FHA, PDZ, Atg8 and PP2A-B56 classes derive largely from metazoan data in ELM and are expected to be present in a dipteran, but two retained hits are lineage-inappropriate and were discarded: LIG_IRFs_LxIS_1 is vertebrate-specific, and LIG_SH2_STAT5 names a STAT paralogue that insects do not have. These classes also act in the cytosol and nucleus, so motif calls are interpretable for the three cytoplasmic candidates and not for ACRADG_006637 and ACRADG_007984, which are predicted to be secreted. LIG_PDZ_Class_1 (RNSSIL, residues 134–139) requires a free C-terminus and is only as reliable as the annotated stop codon. No motif reported here is experimentally established, and no composition-matched null model was run; such a control, scoring how often a predictor maximum coincides with an ELM hit in shuffled or length- and composition-matched decoy sequences, is the natural next step.

The AIUPred per-residue disorder, binding and linker output and the input FASTA are deposited in the project archive; the AIUPred columns of Tables S9 and S10 were recomputed from them. The per-residue outputs of metapredict, flDPnn v1, flDPnn3, MoRFchibi, DisoRDPbind and gget elm are not deposited, so the remaining columns of Tables S9 to S12 are reported as supplied and cannot be independently recomputed.

**Table S9. Intrinsic-disorder predictions for the five candidate proteins.** Values are the percentage of residues called disordered, taken from each tool's own output: the binary call where one is provided (flDPnn v1 and flDPnn3) and a 0.5 threshold on the propensity score otherwise (AIUPred v3.1.3, metapredict, ESpritz). The agreed-disordered column is based on AIUPred, metapredict and flDPnn v1.

| Protein | aa | AIUPred | metapredict | flDPnn v1 | flDPnn3 | ESpritz | Agreed disordered |
|---|---|---|---|---|---|---|---|
| ACRADG_006543 | 139 | 100% | 100% | 100% | 100% | 100% | whole protein |
| ACRADG_000755 | 114 | 88% | 88% | 45% | 100% | 100% | 1–31 |
| ACRADG_008714 | 120 | 73% | 85% | 33% | 100% | 70% | 1–7, 30–62 |
| ACRADG_006637 | 107 | 59% | 76% | 4% | 80% | 95% | 103–107 |
| ACRADG_007984 | 287 | 12% | 68% | 4% | 74% | 0% | 109–118 |

**Table S10. Regional disordered-binding scores in ACRADG_006543.** Values are regional means of the per-residue predictor score; the AIUPred-binding column has been recomputed from the deposited raw output, and the remaining columns are reported as supplied. For DisoRDPbind the discriminating output is its binary call rather than the propensity, which stays between 0.67 and 0.81 across the whole protein; it called residues 77–83 (propensity maximum

0.808 at residue 79) and a single isolated residue at 106, and made no other protein-binding call in any of the five proteins.

| Region | Sequence | AIUPred-binding | MoRFchibi MC | flDPnn v1 protein | DisoRDPbind |
| --- | --- | --- | --- | --- | --- |
| 1–26 | MEESKAPTRRKGKKHDPSGLKKQKEN | 0.71 | 0.60 | 0.80 | 0.70 |
| 36–45 | NTTKSFYSLM | 0.98 | 0.60 | 0.87 | 0.72 |
| 77–90 | TPPTYEIPDKVVTQ | 0.69 | 0.73 | 0.97 | 0.79, called |
| 94–103 | SNDYLTVRQL | 0.93 | 0.62 | 0.87 | 0.73 |
| 103–108 | LKNINE | 0.97 | 0.60 | 0.90 | 0.78 |
| 134–139 | RNSSIL | 0.85 | 0.65 | 0.86 | 0.67 |

**Table S11. MoRFchibi peak statistics across the five candidates.** The peak in ACRADG_000755 falls on the initiator methionine and is a terminal-window artifact; excluding it, ACRADG_006543 carries the only well-defined peak in the set. Every non-terminal maximum except that of ACRADG_006543 falls on a tyrosine, and MoRFchibi weights aromatic residues heavily, so those three may reflect the method rather than the proteins.

| Protein | MC range | Peak | SD above own mean |
| --- | --- | --- | --- |
| ACRADG_006543 | 0.483–0.758 | V88 | +2.9 |
| ACRADG_000755 | 0.427–0.724 | M1 (terminal artifact) | +3.1 |
| ACRADG_007984 | 0.377–0.766 | Y162 | +1.8 |
| ACRADG_006637 | 0.570–0.847 | Y100 | +1.6 |
| ACRADG_008714 | 0.380–0.610 | Y84 | +1.4 |

**Table S12. Retained ELM motif counts and best-supported classes.** Motif density is the retained hit count divided by protein length. ACRADG_007984 is more than twice the length of the others, so its 63 hits largely reflect length; its four separate LIR matches fall in a protein that DisoRDPbind calls entirely non-binding.

| Protein | Motifs retained | Per residue | Best-supported classes | Binding-predictor support |
| --- | --- | --- | --- | --- |
| ACRADG_006543 | 52 | 0.374 | LIG_WW_1, LIG_SH2_SFK_2 / NCK_1, LIG_FHA_1, DOC_WW_Pin1_4 (74–85) | yes, residues 77–90 |
| ACRADG_008714 | 39 | 0.325 | LIG_14-3-3_CanoR_1 (40–46), USP7, SUMO-SIM | none |
| ACRADG_006637 | 33 | 0.308 | LIR (26–35), SH2 × 3, | none |

| Protein | Motifs retained | Per residue | Best-supported classes | Binding-predictor support |
| --- | --- | --- | --- | --- |
| | | | USP7 | |
| ACRADG_007984 | 63 | 0.220 | LIR × 4, SH2_GRB2-like | none |
| ACRADG_000755 | 22 | 0.193 | LIR, PDZ_Class_2, USP7, FHA | none |

**Table S13. *C. macellaria* transcriptome search outcomes per candidate.** Best E-values supplied by the analyst for each query form. ‘Not reported’ means that no value was supplied for that query form; whether this reflects the absence of a hit at the search cutoff has been queried. These E-values derive from a transcriptome assembly and are not on the same scale as the genome searches used for the restriction calls.

| Gene | Restriction | Genomic locus | Coding sequence | Protein |
| --- | --- | --- | --- | --- |
| ACRADG_000755 | *C. hominivorax* | $2.13 \times 10^{-149}$ | not reported | $1.59 \times 10^{-4}$ |
| ACRADG_006543 | *C. hominivorax* | $6.57 \times 10^{-73}$ | $1.57 \times 10^{-16}$ | $9.89 \times 10^{-7}$ |
| ACRADG_006637 | genus | $5.37 \times 10^{-49}$ | $3.02 \times 10^{-114}$ | $2.24 \times 10^{-56}$ |
| ACRADG_007984 | genus | $1.18 \times 10^{-16}$ | not reported | $2.10 \times 10^{-38}$ |
| ACRADG_008714 | genus | 0.0 | not reported | $2.83 \times 10^{-5}$ |

| Gene | Restriction | Genomic locus | Coding sequence | Protein |
| --- | --- | --- | --- | --- |


S2. Flynn JM, Hubley R, Goubert C, Rosen J, Clark AG, Feschotte C, Smit AF. RepeatModeler2 for automated genomic discovery of transposable element families. Proceedings of the National Academy of Sciences. 2020;117(17):9451-9457. doi:10.1073/pnas.1921046117

S3. Bayer PE, Edwards D, Batley J. Bias in resistance gene prediction due to repeat masking. Nature Plants. 2018;4(10):762-765. doi:10.1038/s41477-018-0264-0

S4. Tempel S. Using and Understanding RepeatMasker. In: Bigot Y, editor. Mobile Genetic Elements: Methods and Protocols. Methods in Molecular Biology, vol 859. Humana Press; 2012. p. 29-51. doi:10.1007/978-1-

| Gene | Restriction | Genomic locus | Coding sequence | Protein |
|---|---|---|---|---|
| | | | | 61779-603-6_2 |
| | | | | S5. Baril T, Galbraith JG, Hayward A. Earl Grey: A Fully Automated User-Friendly Transposable Element Annotation and Analysis Pipeline. Molecular Biology and Evolution. 2024;41(4):msae068. doi:10.1093/molbev/msae068 |
| | | | | S6. Wilson, C.J., Choy, W.-Y. & Karttunen, M. (2022). AlphaFold2: A Role for Disordered Protein/Region Prediction? International Journal of Molecular Sciences, 23(9), 4591. doi:10.3390/ijms23094591 |
| | | | | S7. Jumper, J., Evans, R., Pritzel, A., et al. (2021). Highly accurate protein structure prediction with AlphaFold. Nature, 596, 583–589. doi:10.1038/s4158 |

| Gene | Restriction | Genomic locus | Coding sequence | Protein |
| --- | --- | --- | --- | --- |
| | | | | 6-021-03819-2<br><br>S8. Ruff, K.M. & Pappu, R.V. (2021). AlphaFold and Implications for Intrinsically Disordered Proteins. Journal of Molecular Biology, 433(20), 167208. doi:10.1016/j.jmb.2021.167208<br><br>S9. Akdel, M., Pires, D.E.V., Pardo, E.P., et al. (2022). A structural biology community assessment of AlphaFold2 applications. Nature Structural & Molecular Biology, 29, 1056–1067. doi:10.1038/s41594-022-00849-w |
